# Central neuroimmune regulation of pain during sickness

**DOI:** 10.64898/2026.12.14.774030

**Authors:** Jacklyn Nguyen, Sean Manning, Samuel Hedges, Chandler M. Peterson, Michelle Swarov-ski, Clayton M. Carey, Robert Ettaro, Marie Slater, Jared A. Sewell, James A. Gagnon, Jessica A. Osterhout

## Abstract

Heightened pain sensitivity is a hallmark of sickness, yet how the brain contributes to this phenomenon remains largely unknown. Here, we identify a population of sickness-responsive neurons in the ventral bed nucleus of the stria terminalis (vBNST) that regulates pain sensitivity during systemic inflammation. Activation of these neurons induces mechanical and thermal hypersensitivity and affective-motivational pain behaviors without reproducing the broader sickness state. Conversely, neuronal ablation attenuates mechanical hypersensitivity following distinct systemic immune challenges without alleviating thermal hypersensitivity or other sickness symptoms. Molecular profiling reveals expression of inflammatory receptors whose corresponding ligands are upregulated in nearby non-neuronal cells during sickness. Local administration of these ligands induces mechanical hypersensitivity and spontaneous pain-associated behaviors. Furthermore, sickness-responsive vBNST neurons project to regions involved in descending nociceptive modulation and affective pain processing. Together, our findings identify central neuroimmune signaling as a mechanism regulating pain sensitivity and reveal the functional specialization of neural circuits underlying sickness.

## Introduction

In response to infection, the brain generates a set of highly stereotyped physiological and behavioral symptoms, including fever, loss of appetite, fatigue, social withdrawal and heightened pain sensitivity^1,2^. Together, these symptoms represent a coordinated response to infection that alters the physiology and behavior of the host to promote survival. While the immune system detects and eliminates pathogens, the brain transforms information about peripheral immune activity into physiological and behavioral changes. Recent studies have identified neuronal populations that generate several symptoms of sickness, including fever, anorexia, nausea and social withdrawal^3-7^. However, how the brain contributes to the heightened pain sensitivity experienced during sickness remains largely unknown.

Current models of inflammatory pain emphasize the sensitization of peripheral nociceptors by inflammatory mediators^8,9^. Following tissue injury, immune cells release cytokines, chemokines and lipid mediators that alter the excitability of nociceptive sensory neurons, lowering their activation thresholds and amplifying their responses to subsequent stimulation. This mechanism provides a framework for understanding heightened pain sensitivity at sites of tissue injury or localized inflammation. During systemic sickness, however, pain sensitivity can increase throughout the body, including at sites without apparent tissue injury. Indeed, systemic administration of the bacterial endotoxin lipopolysaccharide (LPS) in healthy human subjects rapidly increases sensitivity to several modalities of painful stimulation^10^. Although circulating inflammatory mediators may sensitize peripheral nociceptors during sickness, widespread increases in pain sensitivity raise the possibility that systemic inflammation also recruits central mechanisms that alter nociceptive processing.

Several lines of evidence support a contribution of the central nervous system to sickness-induced hyperalgesia. Previous studies demonstrated that subdiaphragmatic vagotomy attenuates hyperalgesia following systemic immune activation, suggesting that the transmission of peripheral inflammatory signals to the brain contributes to changes in pain sensitivity^11,12^. Furthermore, local administration of inflammatory mediators, including interleukin-1β (IL-1β) and prostaglandin E2 (PGE2), into the preoptic area of the hypothalamus increases thermal pain sensitivity^13,14^. Conversely, pharmacological inhibition of prostaglandin synthesis in the preoptic area prevents thermal hyperalgesia following systemic LPS administration^15^. Notably, administration of PGE2 in the preoptic area alters the activity of neurons in the rostral ventromedial medulla (RVM), a component of the descending pain-modulatory system that bidirectionally regulates nociceptive transmission in the spinal cord^13,16^. Together, these findings suggest that inflammatory signals within the brain can influence pain sensitivity by engaging central pain-modulatory pathways. However, the identity of the immune-responsive neurons underlying these effects remains unknown.

How might systemic inflammation recruit neuronal populations that regulate pain sensitivity? The brain receives information about peripheral immune activity through both neural and humoral mechanisms. Inflammatory signals detected by peripheral sensory neurons are communicated to the brainstem, where they recruit neuronal populations that contribute to sickness physiology and behavior^17,18^. Circulating inflammatory mediators can also be detected by specialized non-neuronal cells at the interfaces between the blood and the brain. We previously identified a mechanism through which endothelial and epithelial cells at the organum vasculosum of the lamina terminalis (OVLT), a circumventricular organ with specialized vascular permeability, detect circulating inflammatory signals and release inflammatory mediators that activate neighboring neurons in the ventral medial preoptic area of the hypothalamus^6^. These neurons, in turn, engage existing homeostatic circuits to generate fever, warmth-seeking behavior and anorexia. These findings establish a mechanism through which locally generated inflammatory signals recruit neuronal populations that modify the operation of established neural circuits. A similar mechanism may underlie sickness-induced hyperalgesia, whereby immune-responsive neuronal populations engage existing pain-processing pathways to increase nociceptive sensitivity during systemic inflammation.

An additional complexity in understanding pain during sickness is that pain encompasses both sensory and affective-motivational components that are regulated by partially distinct neural circuits^19,20^. Noxious stimuli elicit rapid withdrawal responses as well as motivated protective behaviors, including attending to the site of injury and escaping from the stimulus. However, during sickness, heightened pain sensitivity occurs within a physiological and behavioral state characterized by profound changes in locomotion, motivation and social behavior. The behavioral responses to pain may therefore differ considerably between sick and otherwise healthy animals, even when their sensitivity to noxious stimuli is comparable. Understanding the neural basis of pain during sickness requires distinguishing changes in nociceptive sensitivity from changes in the behavioral expression of pain, as well as determining whether the neurons that regulate pain also contribute to the broader sickness response.

Here, we characterize reflexive, affective-motivational and spontaneous pain-associated behaviors during systemic inflammation and identify a population of sickness-responsive neurons in the ventral bed nucleus of the stria terminalis (vBNST) that contributes to heightened pain sensitivity. Activation of these neurons induces mechanical and thermal hypersensitivity and several pain-associated behaviors without reproducing the broader physiological and behavioral state associated with sickness. Conversely, selective ablation of these neurons attenuates mechanical hypersensitivity following distinct systemic immune challenges without attenuating thermal hypersensitivity or fever. Using single-nucleus RNA sequencing, we identify inflammatory receptors expressed by these neurons and corresponding inflammatory ligands upregulated in nearby non-neuronal cells during sickness. Local administration of these inflammatory mediators reproduces features of the pain phenotype induced by neuronal activation. Finally, we identify projections from sickness-responsive vBNST neurons to brain regions involved in both descending nociceptive modulation and affective-motivational pain processing. Together, our findings identify a central neuroimmune mechanism contributing to sickness-induced pain hypersensitivity and reveal how distinct components of pain can be differentially regulated within the broader sickness state.

## Results

### Systemic inflammation enhances pain sensitivity and alters pain-associated behaviors

During sickness, heightened pain sensitivity can occur in the absence of localized tissue injury. However, it is unclear whether systemic inflammation simply increases sensitivity to noxious stimuli or also alters the behavioral responses to these stimuli. To characterize the pain phenotype during acute sickness, we administered the bacterial endotoxin lipopolysaccharide (LPS; 0.1 mg/kg) to mice and examined their responses to mechanical and thermal stimuli two hours later (Fig. 1a). At the time of behavioral testing, LPS-treated mice exhibited significantly elevated body temperatures compared with saline-treated controls (Supplementary Fig. 1a). Using high-speed videography, we quantified the kinematic features of paw withdrawal in response to innocuous (0.2-g von Frey filament) and noxious (2.0-g von Frey filament and pinprick) mechanical stimuli^21^. LPS-treated mice exhibited greater paw withdrawal heights in response to stimulation with both von Frey filaments and greater paw withdrawal velocities in response to the 2.0-g filament and pinprick, without a significant change in the duration of rapid paw withdrawal (Fig. 1b, Supplementary Fig. 1b,c). Furthermore, LPS-treated mice withdrew their paws in response to significantly lower mechanical forces and temperatures than saline-treated controls (Fig. 1c,d). Thus, systemic inflammation both lowers the threshold for paw withdrawal and enhances the magnitude of reflexive responses to mechanical stimulation.

**Figure 1.**
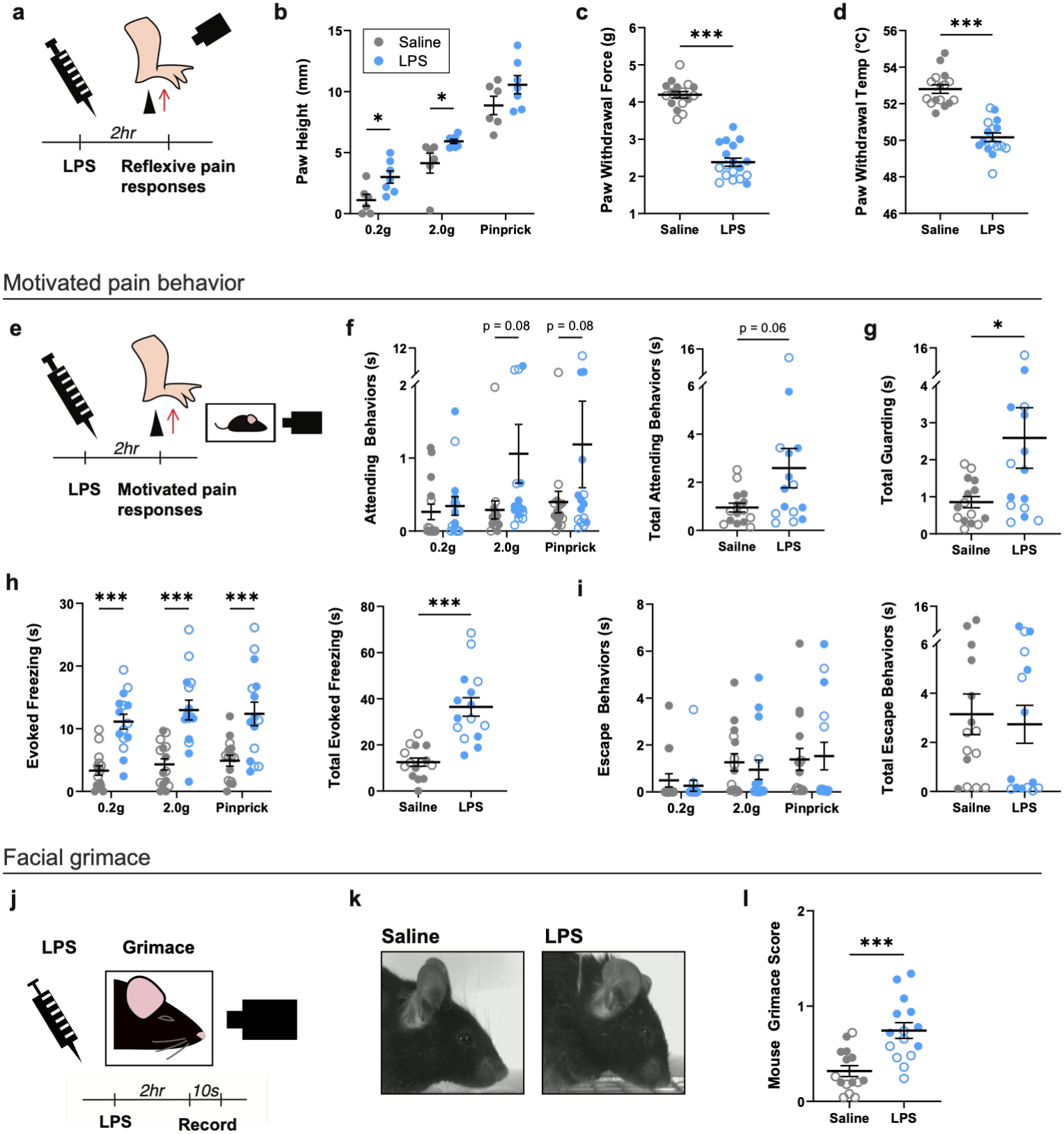
Systemic inflammation enhances pain sensitivity and alters pain-associated behaviors. **(a)** Schematic of the experimental paradigm used to assess reflexive pain responses 2 h following intraperitoneal administration of lipopolysaccharide (LPS; 0.1 mg/kg) or saline. **(b)** Paw withdrawal height following stimulation with a 0.2-g von Frey filament, a 2.0-g von Frey filament or a noxious pinprick (n = 6-7 mice/group). **(c, d)** Mechanical force **(c)** and temperature **(d)** required to elicit paw withdrawal (n = 17-18 and 16 mice/group, respectively). **(e)** Schematic of the experimental paradigm used to assess affective-motivational responses to mechanical stimulation. **(f-i)** Duration of paw-directed attending behaviors **(f)**, guarding **(g)**, stimulus-evoked freezing **(h)** and escape behaviors **(i)**, shown for individual stimuli and/or summed across all three stimuli (n = 14-15 mice/group). **(j)** Schematic of the experimental paradigm used to assess spontaneous pain-associated facial expressions. **(k)** Representative facial images of mice following saline or LPS administration. **(l)** Composite Mouse Grimace Scale (MGS) scores (n = 15 mice/group). Gray and blue indicate saline- and LPS-treated mice, respectively. Filled and open circles represent individual male and female mice, respectively. Data are presented as mean ± SEM. *p < 0.05, **p < 0.01, ***p < 0.001.

Reflexive withdrawal represents only one component of the response to a noxious stimulus. Previous studies have demonstrated that the neural circuits underlying reflexive and affective-motivational pain responses are functionally dissociable^19^. To determine how sickness influences the affective-motivational components of pain, we quantified behaviors associated with attending to and escaping from mechanical stimuli (Fig. 1e). Although LPS-treated mice tended to spend more time attending to the stimulated paw, this difference did not reach statistical significance (Fig. 1f). However, among paw-directed attending behaviors, LPS-treated mice exhibited a significant increase in the duration of paw guarding (Fig. 1g). Interestingly, LPS-treated mice exhibited a pronounced increase in freezing following each of the three mechanical stimuli, while the duration of escape behaviors, including locomotor escape and rearing or turning, remained unchanged (Fig. 1h,i, Supplementary Fig. 1d,e). These findings suggest that systemic inflammation does not uniformly enhance behavioral responses to mechanical stimulation but preferentially increases a subset of protective behaviors.

Individuals often experience pain during sickness even in the absence of an external noxious stimulus. To assess spontaneous pain-associated behaviors in mice, we quantified changes in facial expression using the Mouse Grimace Scale (MGS)^22^ two hours following LPS administration (Fig. 1j,k). LPS-treated mice exhibited significantly higher grimace scores than saline-treated controls (Fig. 1l), with significant increases in a subset of facial action units (Supplementary Fig. 1f). Together, these findings indicate that systemic inflammation increases both stimulus-evoked pain sensitivity and spontaneous behavioral indicators of pain.

Pain during sickness occurs alongside numerous changes in motivated behaviors. To determine how systemic inflammation alters social behavior, we examined the interactions of LPS-treated mice with an unfamiliar conspecific in a resident-intruder assay (Supplementary Fig. 1g). LPS-treated mice exhibited a marked reduction in aggression and social investigation (Supplementary Fig. 1h,i). As the relative allocation of social investigation toward different body regions can vary depending on an animal’s internal state^23^, we also examined the distribution of social investigation. Interestingly, among the social investigations that sick mice performed, a smaller proportion was directed toward the anogenital region and a greater proportion toward the face of the intruder compared with saline-treated controls (Supplementary Fig. 1i). LPS-treated mice also exhibited increased freezing and cornering (Supplementary Fig. 1j,k). LPS-treated mice spent significantly more time in a hunched posture and less time burrowing and self-grooming during the 10-minute resident-intruder encounter (Supplementary Fig. 1l–n). Furthermore, monitoring voluntary wheel running over 48 hours revealed a profound suppression of voluntary activity during the first dark cycle following LPS administration, with activity remaining significantly reduced during the subsequent dark cycle (Supplementary Fig. 1o).

Together, these data reveal that systemic inflammation not only enhances sensitivity to mechanical and thermal stimuli but also alters the repertoire of behaviors elicited by mechanical stimulation and increases spontaneous pain-associated behaviors. Having established the behavioral profile of pain during sickness, we next sought to identify the neuronal populations in the brain that contribute to these responses and determine whether they regulate pain independently of other sickness behaviors.

### Identification of sickness-responsive neurons recruited by noxious stimuli

To identify neuronal populations that contribute to heightened pain sensitivity during sickness, we first asked whether systemic inflammation recruits neurons within established pain-processing pathways. We reasoned that neurons responsive to both systemic inflammation and noxious stimuli may integrate information about the inflammatory state of the animal with incoming nociceptive information. To identify these populations, we used TRAP2;Ai9 mice to permanently label neurons activated during sickness and subsequently examined their recruitment in response to noxious mechanical stimulation^24,25^. We administered 4-hydroxytamoxifen (4-OHT) two hours following an injection of saline or LPS to genetically label neurons activated during the acute sickness response. Two weeks later, when mice had recovered from sickness, we delivered repeated pinprick stimuli to the hind paw and examined Fos expression throughout the brain (Fig. 2a).

**Figure 2.**
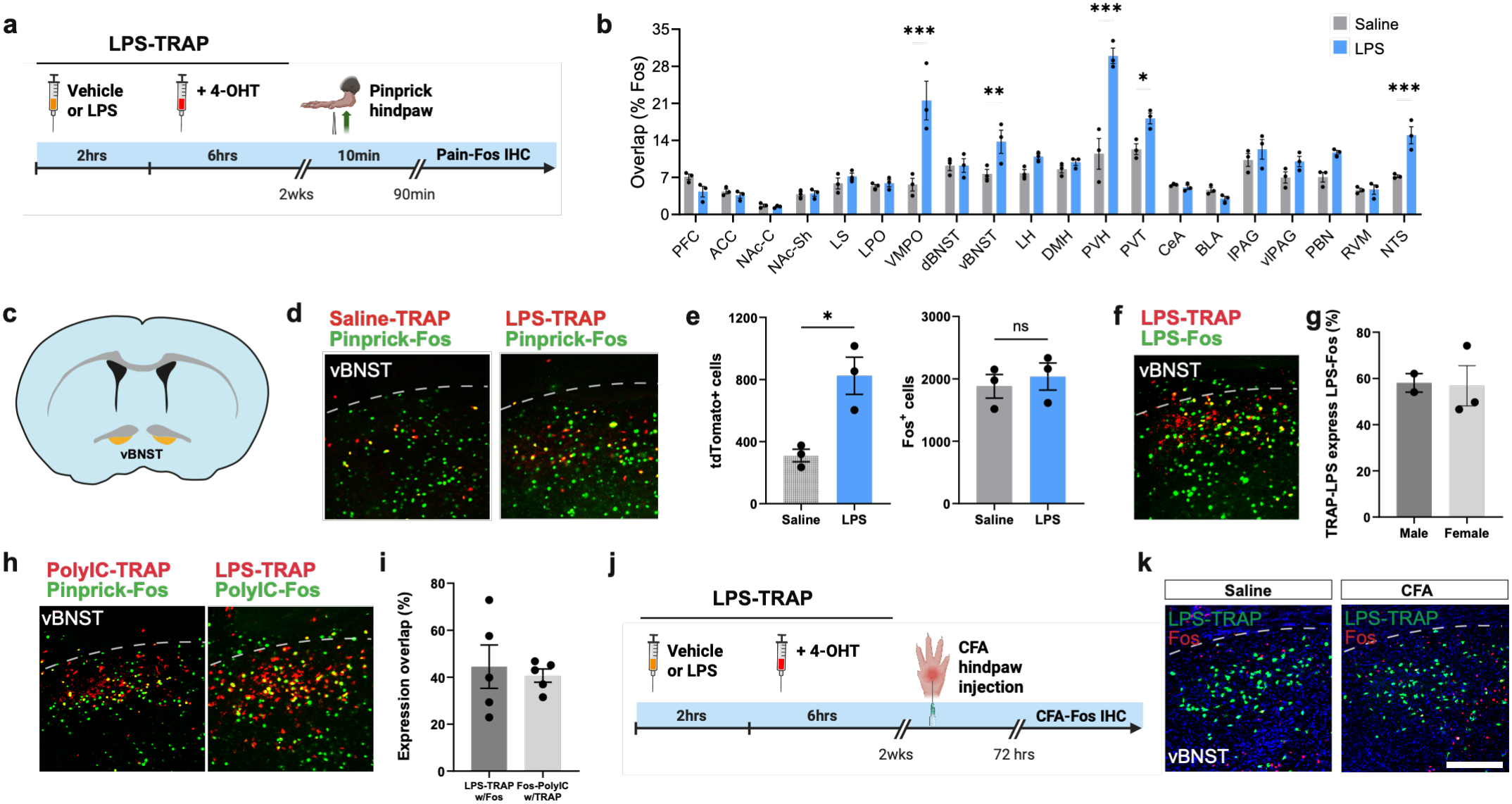
Identification of sickness-responsive vBNST neurons. **(a)** Schematic of the activity-dependent genetic labeling (TRAP) paradigm used to identify neurons recruited by systemic inflammation and subsequent noxious mechanical stimulation. **(b)** Percentage of pinprick-responsive (Fos-positive) neurons that were TRAPed following saline or LPS administration across 20 brain regions (n = 3 mice/group; two-way ANOVA with Šídák’s multiple comparisons). **(c)** Anatomical location of the ventral bed nucleus of the stria terminalis (vBNST). **(d)** Representative fluorescence images of TRAPed (tdTomato-positive) and pinprick-responsive (Fos-positive) neurons in the vBNST following saline- or LPS-TRAP. **(e**) Number of tdTomato-positive and Fos-positive neurons in the vBNST, summed across seven coronal sections per mouse (n = 3 mice/group; unpaired t-tests). **(f)** Representative image and **(g)** percentage of LPS-TRAPed vBNST (vBNST^LPS^) neurons expressing Fos following a second LPS challenge in male and female mice (n = 2-3 mice/sex). **(h)** Representative images of poly(I:C)-TRAPed neurons expressing Fos following noxious pinprick stimulation and LPS-TRAPed neurons expressing Fos following poly(I:C) administration, and **(i)** quantification of reciprocal overlap between LPS-TRAPed and poly(I:C)-responsive neurons (n = 5 mice). (j) Experimental timeline and **(k)** representative fluorescence images of LPS-TRAPed and Fos-positive neurons in the vBNST 72 h following intraplantar administration of saline or complete Freund’s adjuvant (CFA). Scale bar for d,f,h,k = 250 µm. Data are presented as mean ± SEM. *p < 0.05, **p < 0.01, ***p < 0.001; ns, not significant.

Surprisingly, we observed relatively little overlap between neurons recruited by systemic inflammation and noxious stimulation in several brain regions traditionally associated with pain processing, including the anterior cingulate cortex, prefrontal cortex and basolateral amygdala (Fig. 2b, Supplementary Fig. 2c). This led us to consider an alternative possibility in which systemic inflammation recruits immune-responsive neurons outside of canonical pain-processing pathways that, in turn, modulate pain sensitivity. We therefore expanded our analysis to include brain regions previously implicated in the regulation of sickness behaviors. Across the 20 brain regions examined, we observed substantial overlap between sickness- and pinprick-responsive neuronal populations in the ventral bed nucleus of the stria terminalis (vBNST), paraventricular nucleus of the thalamus (PVT) and nucleus of the solitary tract (NTS) (Fig. 2b, Supplementary Fig. 2a,b).

We were particularly interested in the vBNST given its proximity to the preoptic area, where local administration of inflammatory mediators, including interleukin-1β (IL-1β) and prostaglandin E2 (PGE2), has been shown to induce hyperalgesia^13,14^. Furthermore, our previous work demonstrated that inflammatory signals generated by non-neuronal cells at the nearby organum vasculosum of the lamina terminalis (OVLT), a circumventricular organ, recruit neuronal populations in the adjacent preoptic area to generate sickness symptoms^6^. Within the bed nucleus of the stria terminalis, overlap between sickness- and pinprick-responsive neurons was particularly pronounced in the ventral subdivision, with considerably less overlap in the dorsal subdivision (Fig. 2b–d). Although systemic LPS administration significantly increased the number of genetically labeled neurons in the vBNST, the number of neurons recruited by subsequent pinprick stimulation did not differ significantly between saline- and LPS-TRAPed mice (Fig. 2e). Together, these observations motivated us to investigate whether sickness-responsive neurons in the vBNST contribute to pain hypersensitivity during sickness.

To determine whether the neurons recruited by LPS represent a consistently recruited neuronal population during sickness, we examined Fos expression in LPS-TRAPed vBNST (vBNST^LPS^) neurons following a second LPS challenge two weeks later. Approximately 60% of vBNST^LPS^ neurons were recruited by the subsequent LPS challenge in both male and female mice (Fig. 2f,g). We next asked whether recruitment of these neurons was specific to bacterial-associated inflammation or extended to other forms of systemic immune activation. Following administration of the viral mimetic polyinosinic:polycytidylic acid (poly(I:C)), we observed overlap between poly(I:C)-responsive neurons and vBNST^LPS^ neurons. Furthermore, vBNST neurons genetically labeled following poly(I:C) administration were also recruited by subsequent pinprick stimulation (Fig. 2h,i). These findings suggest that overlapping populations of vBNST neurons respond to distinct systemic inflammatory challenges and noxious mechanical stimuli.

Given the recruitment of vBNST^LPS^ neurons during systemic inflammation, we asked whether these neurons were similarly recruited during persistent localized inflammation. We examined Fos expression in vBNST^LPS^ neurons 72 hours following intraplantar administration of complete Freund’s adjuvant (CFA), a commonly used model of inflammatory pain. In contrast to the overlap observed following systemic immune challenges and acute noxious stimulation, we observed little overlap between CFA-responsive and LPS-TRAPed neurons in the vBNST (Fig. 2j,k). Similarly, despite pronounced Fos expression in the PVT following CFA administration, we observed little overlap between CFA-responsive and LPS-TRAPed neurons in this region (Supplementary Fig. 2d). These observations raise the possibility that neuronal populations recruited during systemic sickness are distinct from those recruited during persistent localized inflammation, even though both inflammatory states are associated with heightened pain sensitivity.

### Activation of sickness-responsive vBNST neurons induces pain hypersensitivity

To determine whether recruitment of vBNST^LPS^ neurons is sufficient to increase pain sensitivity, we bilaterally injected TRAP2 mice with a Cre-dependent adeno-associated virus (AAV) encoding the excitatory chemogenetic receptor hM3Dq or a control fluorophore in the vBNST. Two weeks following viral injection, we administered LPS and 4-OHT to selectively express hM3Dq in sickness-responsive vBNST neurons. Following an additional two weeks, we assessed pain sensitivity and sickness-associated behaviors after administration of clozapine-N-oxide (CNO; 3 mg/kg) or saline, in the absence of a concurrent immune challenge (Fig. 3a).

**Figure 3.**
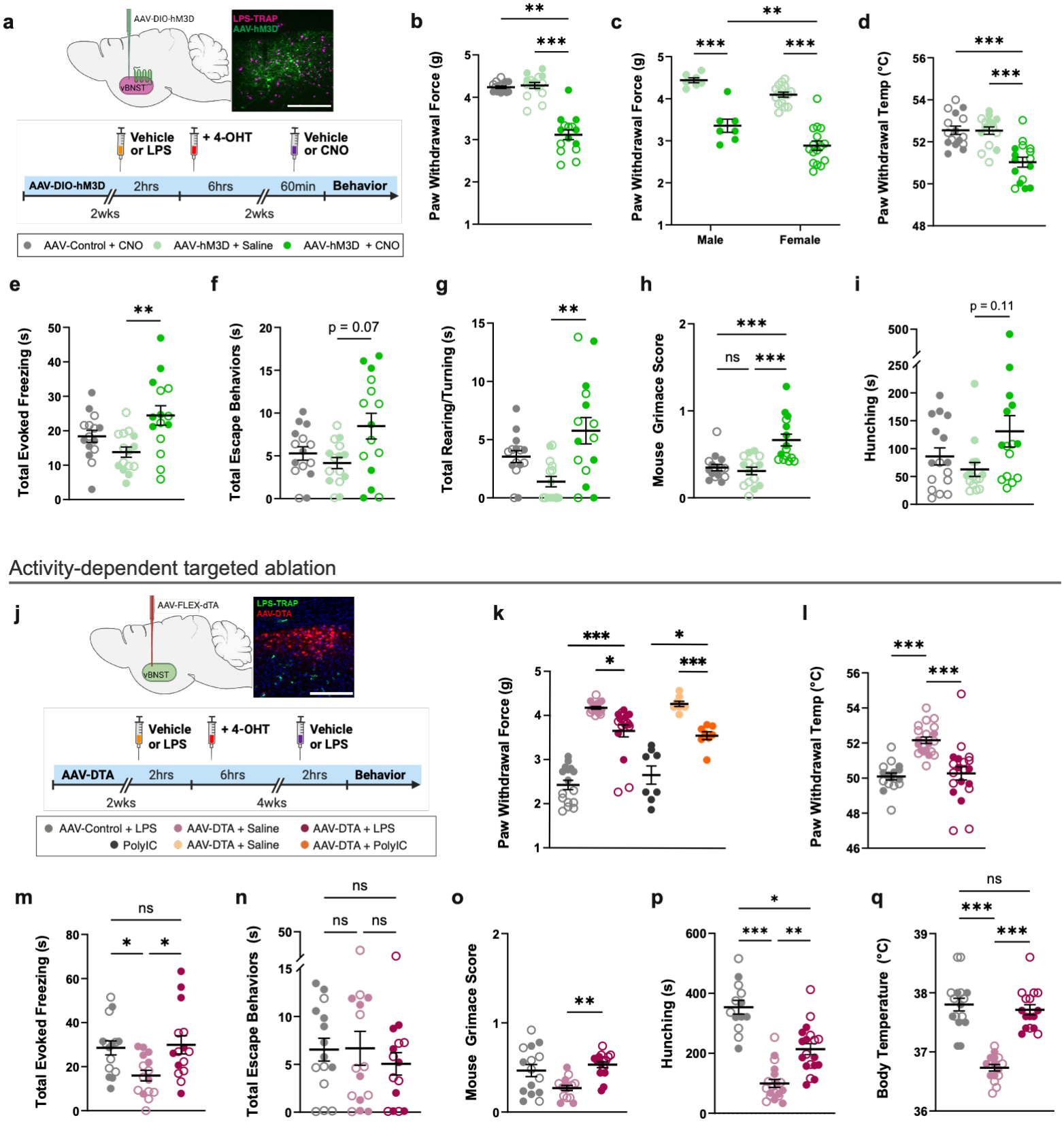
Sickness-responsive vBNST neurons are critical for hypersensitivity during systemic inflammation. **(a)** Schematic of the experimental paradigm and representative fluorescence image of Cre-dependent hM3Dq expression in vBNSTLPS neurons. Scale bar, 250 µm. (b,c) Mechanical paw withdrawal thresholds following chemogenetic activation of vBNST^LPS^ neurons, with males and females analyzed together (b; n = 15-16 mice/group) or separately **(c). (d)** Thermal paw withdrawal thresholds (n = 16 mice/group). **(e-g)** Total duration of stimulus-evoked freezing **(e)**, escape behaviors **(f)** and rearing or turning **(g)** following mechanical stimulation (n = 15 mice/group). **(h)** Composite Mouse Grimace Scale (MGS) scores (n = 15 mice/group). **(i)** Duration of hunching (n = 15-16 mice/group). **(j)** Schematic of the experimental paradigm used to selectively ablate vBNST^LPS^ neurons via Cre-dependent expression of diphtheria toxin subunit A (DTA). Representative image showing LPS-TRAPed neurons (ZsGreen1) and viral expression in the vBNST. Scale bar = 250 µm. **(k)** Mechanical paw withdrawal thresholds 2 h following administration of saline, LPS or poly(I:C). (**l)** Thermal paw withdrawal thresholds (n = 16-21 mice/group). **(m**,**n)** Total duration of stimulus-evoked freezing **(m)** and escape behaviors **(n)** following mechanical stimulation (n = 15 mice/group). **(o)** Composite Mouse Grimace Scale (MGS) scores (n = 15-16 mice/group). **(p)** Duration of hunching (n = 13-19 mice/group). **(q)** Body temperature 2 h following saline or LPS administration (n = 16 mice/group). Filled and open circles represent individual male and female mice, respectively. Data are presented as mean ± SEM. *p < 0.05, **p < 0.01, ***p < 0.001. ns, not significant.

Chemogenetic activation of vBNST^LPS^ neurons significantly reduced the mechanical force required to elicit paw withdrawal compared with both control groups (Fig. 3b). Given differences in baseline mechanical sensitivity between males and females, we examined the effects of neuronal activation in each sex independently. Although activation increased mechanical sensitivity in both sexes, females exhibited a more pronounced mechanical hypersensitivity phenotype (Fig. 3c). Activation of vBNST^LPS^ neurons also significantly reduced the temperature required to elicit paw withdrawal (Fig. 3d). Thus, recruitment of a population of sickness-responsive neurons in the brain is sufficient to induce both mechanical and thermal hypersensitivity in the absence of a concurrent systemic immune challenge.

We next asked whether activation of vBNST^LPS^ neurons also reproduces changes in the affective-motivational responses to mechanical stimulation observed during sickness. Similar to the effects of systemic inflammation, activation of vBNST^LPS^ neurons increased stimulus-evoked freezing (Fig. 3e). Interestingly, although systemic inflammation did not increase escape behaviors, activation of vBNST^LPS^ neurons tended to increase the total duration of escape behaviors and significantly increased rearing and turning following mechanical stimulation (Fig. 3f,g). These findings suggest that vBNST^LPS^ neurons can engage escape-related affective-motivational pain behaviors that may otherwise be suppressed by the broader sickness state. In contrast, activation did not significantly alter paw-directed attending or guarding behaviors (Supplementary Fig. 3a,b). Furthermore, in the absence of an external noxious stimulus, activation of vBNST^LPS^ neurons significantly increased facial grimace scores (Fig. 3h). Thus, activation of sickness-responsive vBNST neurons influences multiple dimensions of pain, including reflexive, affective-motivational and spontaneous pain-associated responses.

Given the profound suppression of voluntary activity during sickness, we asked whether increased stimulus-evoked freezing could be attributed to a generalized reduction in locomotor activity. In contrast to systemic LPS administration, activation of vBNST^LPS^ neurons did not significantly alter voluntary wheel running over the subsequent 48 hours (Supplementary Fig. 3j). Moreover, given the well-established role of the BNST in anxiety-related behaviors, we considered the possibility that activation of vBNST^LPS^ neurons increases anxiety, which could contribute to changes in pain sensitivity and stimulus-evoked behaviors. However, activation did not significantly alter the total distance traveled or the time spent in the center or periphery of an open field in either male or female mice (Supplementary Fig. 3m,n). Thus, activation of vBNST^LPS^ neurons increases stimulus-evoked freezing without producing detectable changes in general locomotor activity or anxiety-like behavior in the open-field assay.

To determine the extent to which activation of vBNST^LPS^ neurons reproduces the behavioral state associated with sickness, we examined the effects of activation on social and other behaviors during the 10-minute resident-intruder encounter. Interestingly, despite exhibiting heightened pain sensitivity, mice in which vBNST^LPS^ neurons were activated spent more time investigating an unfamiliar conspecific than control virus-expressing mice, without an apparent change in the relative distribution of social investigation (Supplementary Fig. 3c). Although activation reduced aggressive behaviors relative to saline administration in hM3Dq-expressing mice, it did not reproduce the increase in defensive behaviors, including freezing and cornering, observed during social encounters in sick mice (Supplementary Fig. 3d–f). Notably, activation increased freezing following mechanical stimulation but not during social encounters, suggesting that these neurons promote freezing in a stimulus-dependent manner rather than generating a generalized defensive behavioral state. Furthermore, activation did not significantly alter burrowing or self-grooming (Supplementary Fig. 3g,h). Together, these findings dissociate heightened pain sensitivity from the social withdrawal and defensive behaviors characteristic of sickness.

Although activation of vBNST^LPS^ neurons did not significantly increase hunching during the resident-intruder encounter when males and females were analyzed together, examination of each sex independently revealed a significant increase in hunching in males but not females (Fig. 3i, Supplementary Fig. 3i). Interestingly, this pattern contrasts with the more pronounced mechanical hypersensitivity phenotype observed in females, suggesting that recruitment of the same neuronal population may differentially influence the expression of pain-associated behaviors in males and females. Activation of vBNST^LPS^ neurons also reduced food consumption over a one-hour period (Supplementary Fig. 3l).

Given the proximity of vBNST^LPS^ neurons to immune-responsive neuronal populations in the preoptic area that regulate fever during sickness, we also examined the effects of their activation on body temperature. Despite inducing several features of sickness-associated pain, including thermal hypersensitivity, activation of vBNST^LPS^ neurons did not significantly alter body temperature (Supplementary Fig. 3k). These findings suggest that anatomically neighboring populations of sickness-responsive neurons regulate distinct components of the sickness response.

Together, these findings demonstrate that recruitment of sickness-responsive vBNST neurons is sufficient to generate mechanical and thermal hypersensitivity and engage both reflexive and affective-motivational components of pain without reproducing the broader behavioral and physiological state associated with systemic inflammation. Moreover, the emergence of escape-related behaviors following neuronal activation suggests that the sickness state itself may shape the behavioral expression of pain. We next sought to determine whether recruitment of these neurons contributes to the development of pain hypersensitivity during sickness.

### Sickness-responsive vBNST neurons contribute to mechanical hypersensitivity during systemic inflammation

Having established that activation of vBNST^LPS^ neurons is sufficient to induce pain hypersensitivity, we next asked whether recruitment of these neurons contributes to heightened pain sensitivity during sickness. To selectively ablate vBNST^LP^S neurons, we bilaterally injected TRAP2 mice with a Cre-dependent AAV encoding diphtheria toxin subunit A (DTA) or a control fluorophore in the vBNST, using a previously established approach to ablate sickness-responsive neuronal populations6. Two weeks following viral injection, we administered LPS and 4-OHT to induce DTA expression in sickness-responsive vBNST neurons. Four weeks later, we assessed pain sensitivity and sickness-associated behaviors two hours following administration of LPS or saline (Fig. 3j).

Ablation of vBNST^LPS^ neurons significantly attenuated the reduction in mechanical paw withdrawal thresholds induced by systemic LPS administration (Fig. 3k). Given the overlap between neuronal populations recruited by LPS and poly(I:C) in the vBNST, we asked whether these neurons also contribute to mechanical hypersensitivity following other forms of systemic immune activation. Indeed, ablation of vBNST^LPS^ neurons also significantly attenuated mechanical hypersensitivity following administration of poly(I:C) (Fig. 3k). These findings identify a common neuronal population that contributes to mechanical hypersensitivity induced by distinct systemic inflammatory challenges. Interestingly, despite the ability of vBNST^LPS^ neurons to induce both mechanical and thermal hypersensitivity when activated in the absence of systemic inflammation, ablation of these neurons did not significantly attenuate LPS-induced thermal hypersensitivity (Fig. 3l). Thus, mechanical and thermal hypersensitivity during sickness exhibit differential dependence on sickness-responsive vBNST neurons.

We next examined whether attenuation of mechanical hypersensitivity was accompanied by changes in affective-motivational responses to mechanical stimulation. Despite the increase in mechanical withdrawal thresholds following ablation, mice continued to exhibit increased stimulus-evoked freezing during sickness (Fig. 3m, Supplementary Fig. 4e). Although ablation reduced locomotor escape following stimulation with the 2.0-g von Frey filament, we observed no significant differences in the total duration of escape behaviors or rearing and turning between LPS-treated control and ablated mice (Fig. 3n, Supplementary Fig. 4b,c,f). Ablation also did not significantly alter paw-directed attending or guarding behaviors during sickness (Supplementary Fig. 4a,d). Spontaneous facial grimace persisted following ablation of vBNST^LPS^ neurons (Fig. 3o). These findings demonstrate that attenuation of mechanical hypersensitivity does not necessarily alleviate other behavioral manifestations of pain during sickness.

In contrast to the persistence of facial grimace, ablation of vBNST^LP^S neurons significantly reduced the amount of time sick mice spent in a hunched posture, although hunching remained elevated relative to saline-treated mice (Fig. 3p). Thus, vBNST^LP^S neurons contribute to both heightened mechanical sensitivity and a spontaneous postural change associated with sickness.

Given our observation that activation of vBNST^LP^S neurons does not reproduce the social withdrawal and defensive behavioral state associated with sickness, we asked whether ablation of these neurons alleviates these behaviors during systemic inflammation. Ablation did not significantly attenuate the reductions in aggression or social investigation associated with sickness, nor did it alter the relative distribution of social investigation (Supplementary Fig. 4g,h). Furthermore, ablation did not significantly reduce defensive behaviors, including freezing and cornering, during social encounters (Supplementary Fig. 4i,j). We also observed no significant differences in burrowing or self-grooming between LPS-treated control and ablated mice (Supplementary Fig. 4l,m). Similarly, the suppression of voluntary wheel running following systemic LPS administration persisted following ablation of vBNST^LPS^ neurons (Supplementary Fig. 4k). Thus, the attenuation of mechanical hypersensitivity following neuronal ablation occurs independently of a detectable alleviation of the broader behavioral state associated with sickness.

Consistent with the observation that activation of vBNST^LPS^ neurons did not alter body temperature, ablation of these neurons did not significantly attenuate LPS-induced fever (Fig. 3q). Together, the activation and ablation experiments functionally distinguish these neurons from nearby sickness-responsive neuronal populations in the preoptic area that regulate fever.

Collectively, these findings identify sickness-responsive vBNST neurons as a central substrate for mechanical hypersensitivity across distinct systemic inflammatory challenges and reveal that different components of sickness-associated pain are dissociable at the neuronal population level. Having established a causal contribution of vBNST^LPS^ neurons to mechanical hypersensitivity during sickness, we next sought to identify the inflammatory signals that may recruit these neurons during systemic immune activation.

### Local inflammatory signaling in the vBNST induces pain hypersensitivity

Having established that sickness-responsive vBNST neurons contribute to mechanical hypersensitivity during systemic inflammation, we next asked how these neurons receive information about the inflammatory state of the animal. Our previous work demonstrated that systemic inflammation induces the production of inflammatory mediators by barrier-associated non-neuronal cells at the OVLT, which subsequently alter the activity of neurons in the surrounding preoptic area6. Given the proximity of the vBNST to the OVLT, we hypothesized that a similar mechanism may recruit vBNST^LPS^ neurons during sickness.

To identify inflammatory signals capable of modulating the activity of vBNST^LP^S neurons, we first sought to establish the molecular identity of these neurons. We performed single-nucleus RNA sequencing (snRNA-seq) of the preoptic region, including the vBNST, two hours following systemic administration of LPS or saline (Fig. 4a). Clustering of the neuronal populations revealed transcriptionally distinct cell types, several of which expressed Fos following systemic LPS administration (Fig. 4b,c, Supplementary Fig. 5a). To identify LPS-responsive neuronal populations, we selected clusters containing more than 10 Fos-positive nuclei, exhibiting a log_2_ fold change of at least 1.5 in the percentage of Fos-expressing nuclei following LPS administration relative to saline controls, and in which at least 1.5% of nuclei within the cluster across pooled LPS and saline samples expressed Fos. Four neuronal clusters (5, 21, 28 and 32) met these criteria (Fig. 4d, Supplementary Fig. 5b).

**Figure 4.**
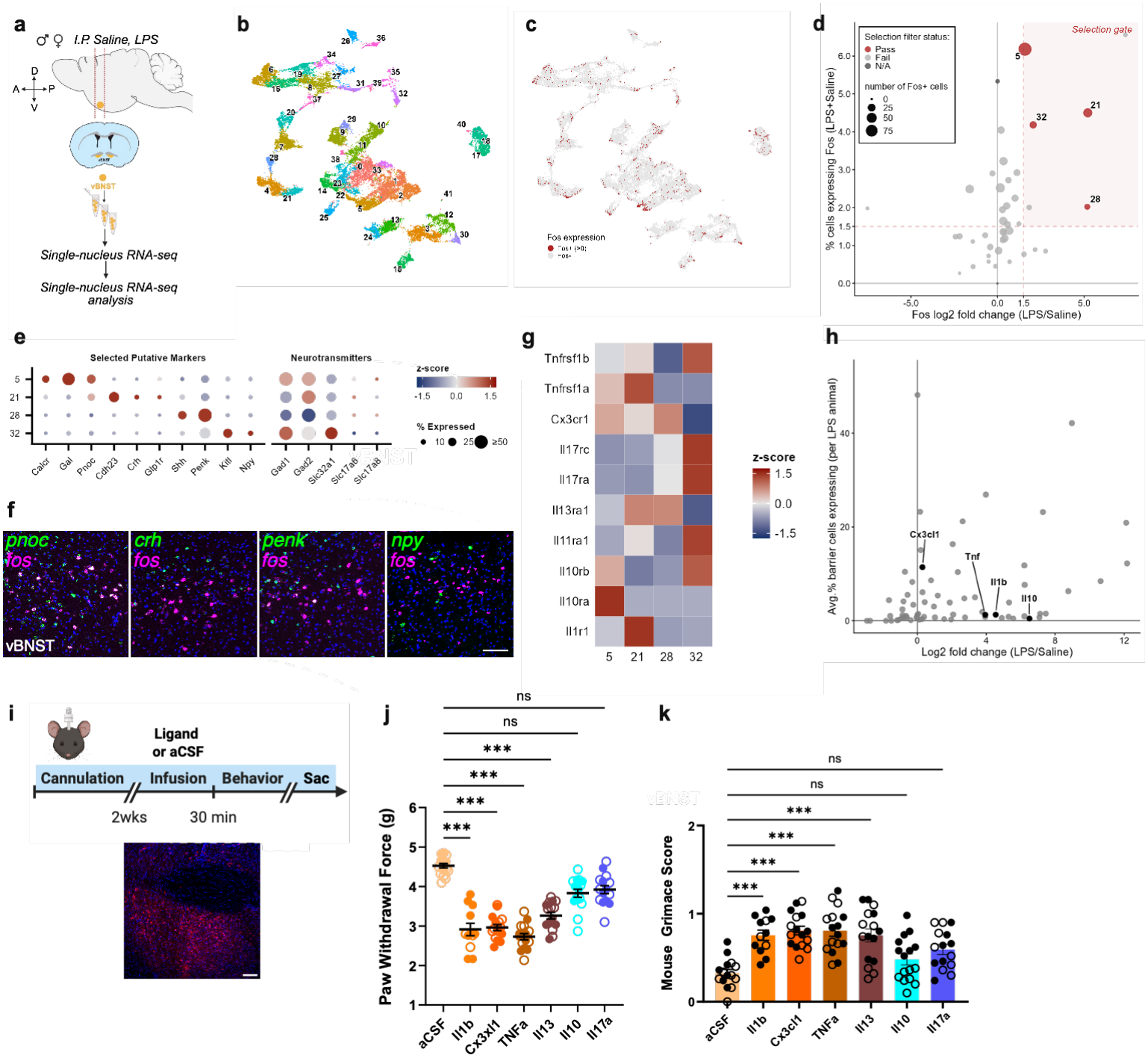
Local inflammatory signaling in the vBNST induces pain hypersensitivity. (a) Schematic of tissue collection from the vBNST and surrounding preoptic region for single-nucleus RNA sequencing (snRNA-seq) 2 h following saline or LPS administration (n = 6 biological replicates/condition, five mice/replicate). (b) Uniform manifold approximation and projection (UMAP) of 42 transcriptionally distinct neuronal clusters from 38,743 nuclei. (c) Distribution of Fos-expressing nuclei across neuronal clusters. (d) Percentage of Fos-expressing nuclei across pooled LPS and saline samples and log_2_ fold change in the percentage of Fos-expressing nuclei following LPS administration relative to saline controls. Dot size indicates the number of Fos-expressing nuclei within each cluster. Four neuronal clusters met the selection criteria (red). (e) Dot plot showing the expression of selected molecular markers and neurotransmitter-associated genes across the four LPS-responsive neuronal clusters. Dot size represents the percentage of nuclei expressing each gene, and color represents relative expression (z-score). (f) Representative fluorescent in situ hybridization images showing expression of Pnoc, Crh, Penk or Npy (green) and Fos (magenta) in the vBNST following systemic LPS administration. Nuclei are labeled with DAPI (blue). (g) Relative expression of inflammatory receptors across the four LPS-responsive neuronal clusters, expressed as gene-wise z-scores. (h) Changes in inflammatory ligand expression in barrier- and vascular-associated non-neuronal cells following systemic LPS administration. (i) Schematic of the experimental paradigm used to administer inflammatory mediators near the vBNST and representative fluorescence image showing the distribution of locally infused Alexa Fluor 594-conjugated dextran (10 kDa). (j, k) Mechanical paw withdrawal thresholds (j; n = 12-17 mice/group) and composite Mouse Grimace Scale (MGS) scores (k; n = 12-16 mice/group) following local administration of inflammatory mediators or artificial cerebrospinal fluid (aCSF). Behavioral testing was performed 30 min following infusion. Statistical comparisons in j and k were performed using Kruskal-Wallis tests followed by Dunn’s multiple comparisons with aCSF as the reference condition. Filled and open circles represent individual male and female mice, respectively. Scale bars = 100 µm (f) and 100 µm (i). Data are presented as mean ± SEM. *p < 0.05, **p < 0.01, ***p < 0.001; ns, not significant.

We next examined the expression of molecular markers and neurotransmitter-associated genes to distinguish these neuronal populations (Fig. 4e, Supplementary Fig. 5c). As anticipated, we identified a neuronal population expressing Calcr and Gal (cluster 5), molecular markers of the previously characterized sickness-responsive neurons in the ventromedial preoptic area (VMPO)^6^. To distinguish between the remaining neuronal populations, we examined the expression of molecular markers in Fos-expressing neurons in the vBNST using multiplexed fluorescent in situ hybridization. We observed little overlap between Fos and either Penk or Npy, markers associated with clusters 28 and 32, respectively. We also observed little overlap with Crh, a molecular marker of a previously characterized population of vBNST neurons. In contrast, we observed co-expression of Fos and Pnoc, which encodes the neuropeptide precursor prepronociceptin and is expressed by neurons in cluster 21 (Fig. 4f). Together, these observations support the identification of cluster 21 as the sickness-responsive neuronal population we identified in the vBNST.

To determine which inflammatory signals may recruit vBNST^LPS^ neurons during sickness, we compared the expression of receptors for inflammatory mediators across the four LPS-responsive neuronal populations (Fig. 4g, Supplementary Fig. 5d). Cluster 21 exhibited relatively enriched expression of Il1r1 and Tnfrsf1a, which encode receptors for interleukin-1β (IL-1β) and tumor necrosis factor-α (TNF-α), respectively, as well as expression of Cx3cr1, which encodes the receptor for the chemokine CX3CL1 (fractalkine). Interestingly, these neurons also expressed Il13ra1, which encodes a component of the receptor complex for the type 2 cytokine IL-13. The expression of receptors for inflammatory mediators associated with distinct types of immune responses raises the possibility that vBNST^LPS^ neurons are recruited not only during bacterial or viral infections but also during type 2 inflammatory responses, such as those associated with allergies.

We next asked whether the inflammatory ligands corresponding to these receptors are generated locally in the brain following systemic inflammation. We examined changes in gene expression across barrier- and vascular-associated cell populations, which we previously identified as a source of inflammatory mediators following systemic LPS administration. Among the genes upregulated in these cells following LPS administration were Cx3cl1, Tnf and Il1b (Fig. 4h). Thus, systemic inflammation induces the expression of inflammatory ligands in nearby non-neuronal cells, while vBNST^LPS^ neurons express the corresponding receptors. Locally generated inflammatory signals may therefore provide a means of recruiting these neurons during sickness.

To determine whether local inflammatory signaling in the vBNST is sufficient to induce pain hypersensitivity, we implanted cannulas targeting the vBNST to deliver inflammatory mediators in the absence of a systemic immune challenge. To establish an infusion volume that would restrict delivery to the vicinity of the vBNST, we infused fluorescently conjugated 10-kDa dextran, selected to approximate the molecular weight of the inflammatory mediators being tested. Based on the spatial distribution of the fluorescent tracer, we selected an infusion volume of 200 nL for subsequent experiments (Fig. 4i). We individually infused inflammatory mediators or artificial cerebrospinal fluid (aCSF) and assessed pain-associated behaviors 30 minutes later.

Local administration of IL-1β, CX3CL1 or TNF-α significantly reduced the mechanical force required to elicit paw withdrawal compared with aCSF administration (Fig. 4j). Furthermore, local administration of IL-13 also induced mechanical hypersensitivity, demonstrating that a cytokine associated with type 2 immune responses can similarly influence pain sensitivity through local actions in the vBNST.

To determine whether heightened pain sensitivity was a general consequence of exposing the vBNST to inflammatory mediators or was associated with the receptor expression profile of vBNST^LPS^ neurons, we examined the effects of two additional cytokines. We selected IL-10, an immunoregulatory cytokine whose expression increased in barrier- and vascular-associated cells following LPS administration but whose receptors were not appreciably expressed by neurons in cluster 21, and IL-17A, a pro-inflammatory cytokine whose receptors were similarly not appreciably expressed by these neurons. In contrast to IL-1β, CX3CL1, TNF-α and IL-13, local administration of either IL-10 or IL-17A did not significantly alter mechanical withdrawal thresholds compared with aCSF administration (Fig. 4j). These findings suggest that the ability of inflammatory mediators to induce mechanical hypersensitivity through local actions in the vBNST corresponds to the inflammatory receptor expression profile of vBNST^LPS^ neurons.

Given that activation of vBNST^LPS^ neurons also increased spontaneous facial grimace, we examined whether local administration of inflammatory mediators could similarly induce spontaneous pain-associated behaviors. We quantified facial grimace prior to assessing mechanical withdrawal thresholds to avoid the confounding effects of mechanical stimulation on facial expressions. Consistent with their effects on mechanical sensitivity, local administration of IL-1β, CX3CL1, TNF-α or IL-13 significantly increased facial grimace scores compared with aCSF administration, whereas neither IL-10 nor IL-17A significantly altered composite grimace scores (Fig. 4k). Thus, local administration of inflammatory mediators with corresponding receptors expressed by vBNST^LPS^ neurons reproduces both mechanical hypersensitivity and spontaneous pain-associated behaviors induced by chemogenetic activation of these neurons.

Together, these findings demonstrate that local inflammatory signaling within the brain is sufficient to induce features of sickness-associated pain and suggest a mechanism through which peripheral immune activation recruits central pain-modulating neuronal populations. Having identified inflammatory signals that may recruit vBNST^LPS^ neurons during sickness, we next sought to identify the neural pathways through which these neurons influence pain processing.

### Sickness-responsive vBNST neurons project to regions involved in pain processing and sickness behaviors

Having identified inflammatory signals that may recruit vBNST^LPS^ neurons during sickness, we next sought to identify the neural pathways through which these neurons may influence pain processing. To examine the axonal projections of vBNST^LPS^ neurons, we injected a Cre-dependent AAV encoding membrane-targeted green fluorescent protein (mGFP) and synaptophysin-mRuby into the vBNST of TRAP2 mice. Two weeks following viral injection, we administered LPS and 4-OHT to selectively label sickness-responsive vBNST neurons. Two weeks later, we examined the distribution of mGFP-labeled axons throughout the brain (Fig. 5a). We identified a distributed network of projection fields that were consistently observed across six animals (Fig. 5b).

**Figure 5.**
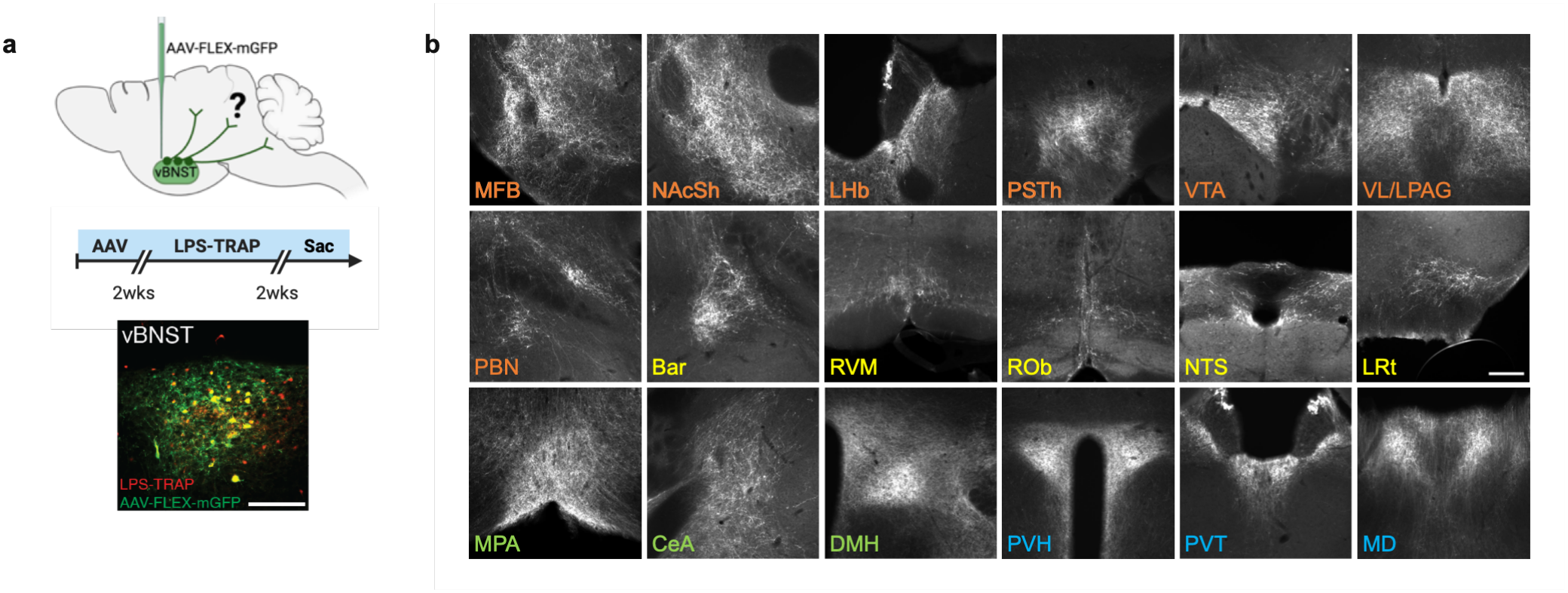
Sickness-responsive vBNST neurons project to regions involved in pain processing and sickness behaviors. **(a)** Schematic of the experimental paradigm used to identify axonal projections of vBNST^LPS^ neurons through activity-dependent expression of membrane-targeted green fluorescent protein (mGFP) and representative fluorescence image of viral expression in the vBNST. ^**(b)**^ Representative fluorescence images of mGFP-labeled axons originating from vBNST^LPS^ neurons in forebrain and brainstem regions. Projection fields were consistently observed across six male mice. MFB, medial forebrain bundle; NAcSh, nucleus accumbens shell; LHb, lateral habenula; PSTh, parasubthalamic nucleus; VTA, ventral tegmental area; VL/LPAG, ventrolateral and lateral periaqueductal gray; PBN, parabrachial nucleus; Bar, Barrington’s nucleus; RVM, rostral ventromedial medulla; ROb, nucleus raphe obscurus; NTS, nucleus of the solitary tract; LRt, lateral reticular nucleus; MPA, medial preoptic area; CeA, central amygdala; DMH, dorsomedial hypothalamus; PVH, paraventricular hypothalamic nucleus; PVT, paraventricular thalamic nucleus; MD, mediodorsal thalamic nucleus. Scale bars = 200 µm.

Given the effects of vBNST^LPS^ neuronal manipulation on reflexive paw withdrawal thresholds, we were particularly interested in projections to regions involved in the descending modulation of nociceptive processing. We observed labeled axons in both the lateral and ventrolateral periaqueductal gray (PAG) and the rostral ventromedial medulla (RVM), two principal components of the descending pain-modulatory system16. Labeled axons were also present in several other brainstem regions implicated in nociceptive processing and modulation, including Barrington’s nucleus (Bar), the nucleus raphe obscurus (ROb), the nucleus of the solitary tract (NTS) and the lateral reticular nucleus (LRt) (Fig. 5b). These projections identify potential anatomical pathways through which sickness-responsive neurons could modulate the transmission of nociceptive information from the periphery to the brain.

Consistent with the effects of vBNST^LPS^ neuronal activation on affective-motivational pain behaviors, we also observed projections to several regions implicated in the affective and motivational dimensions of pain, including the nucleus accumbens shell (NAcSh), lateral habenula (LHb), parasubthalamic nucleus (PSTh), ventral tegmental area (VTA) and parabrachial nucleus (PBN). Projections to these regions provide potential pathways through which vBNST^LPS^ neurons could influence motivated behavioral responses to noxious stimuli.

Furthermore, vBNST^LPS^ neurons projected to regions previously implicated in the regulation of sickness behaviors, including the medial preoptic area (MPA), central amygdala (CeA) and dorsomedial hypothalamus (DMH), as well as regions involved in the integration of sensory, physiological and motivational information, including the paraventricular hypothalamic nucleus (PVH), paraventricular thalamus (PVT) and mediodorsal thalamus (MD). Labeled axons were also observed within the medial forebrain bundle (MFB) (Fig. 5b).

Together, these anatomical findings suggest that vBNST^LPS^ neurons are positioned to influence multiple dimensions of pain through projections to both descending nociceptive modulatory pathways and regions involved in higher-order affective and motivational processing. These findings support a model in which locally generated inflammatory signals recruit sickness-responsive neuronal populations that, in turn, modulate existing pain-processing networks, providing a mechanism through which the immune state of an animal can influence its sensitivity and behavioral responses to noxious stimuli.

## Discussion

Heightened pain sensitivity is a hallmark of systemic sickness, yet the neural mechanisms underlying this phenomenon have remained largely unknown. Here, we identify a population of sickness-responsive neurons in the vBNST that contributes to mechanical hypersensitivity during systemic inflammation. These neurons are recruited by distinct systemic immune challenges and express receptors for inflammatory mediators that, when administered locally, reproduce several features of the pain phenotype induced by neuronal activation. Furthermore, manipulating these neurons dissociates different components of sickness-associated pain from one another and from the broader sickness response. Together, our findings establish that heightened pain sensitivity is, in part, an actively regulated component of the sickness response generated by the brain.

Current models of inflammatory pain emphasize the sensitization of peripheral nociceptors by inflammatory mediators^8,9^. While this mechanism likely contributes to heightened pain sensitivity during sickness, our findings demonstrate that systemic inflammation also recruits central neuronal populations that modulate pain sensitivity. Interestingly, vBNST^LPS^ neurons were recruited by both LPS and poly(I:C), and ablation of these neurons attenuated mechanical hypersensitivity induced by either immune challenge. In contrast, we observed little recruitment of these neurons during persistent localized inflammation induced by CFA. Although additional inflammatory pain models and time points remain to be examined, these findings raise the possibility that the neural mechanisms underlying inflammatory pain depend not only on the presence of inflammation but also on the nature and distribution of the immune response.

The BNST has previously been implicated in the affective consequences of pain, particularly pain-associated aversion, anxiety and depression-like behaviors. Much of this work has focused on corticotropin-releasing hormone (CRH)-expressing neurons and CRH signaling in the anterolateral and oval subdivisions of the BNST^26^. In contrast, sickness-responsive neurons in the vBNST exhibited little overlap with Crh-expressing neurons, and their activation increased pain sensitivity without detectable changes in anxiety-like behavior in the open-field assay. These findings suggest that molecularly and anatomically distinct neuronal populations within the BNST may regulate different aspects of pain. Interestingly, vBNST^LPS^ neurons expressed Pnoc, which encodes the precursor of the endogenous opioid-like peptide nociceptin/orphanin FQ. Nociceptin has complex effects on nociceptive processing, and Pnoc-expressing neurons in the BNST have been implicated in regulating physiological arousal in response to motivationally salient stimuli and in suppressing food consumption^27,28^. These observations are particularly relevant given the effects of vBNST^LPS^ neuronal activation on pain sensitivity, motivated behaviors and feeding. Whether sickness-responsive neurons belong to previously characterized Pnoc-expressing populations and whether nociceptin signaling contributes to sickness-induced hyperalgesia remain important questions.

Our findings also suggest a mechanism through which systemic inflammation recruits central pain-modulating neuronal populations. Previous studies demonstrated that local administration of inflammatory mediators into the preoptic area increases thermal pain sensitivity and alters the activity of descending pain-modulatory neurons in the RVM^13,14^. We extend these observations by identifying a neuronal population near the preoptic area that expresses receptors for inflammatory mediators upregulated by barrier- and vascular-associated cells during systemic inflammation.

Notably, the ability of locally administered inflammatory mediators to induce mechanical hypersensitivity and spontaneous facial grimace corresponded to the inflammatory receptor expression profile of these neurons. This suggests that the repertoire of inflammatory receptors expressed by individual neuronal populations may determine how locally generated immune signals are translated into distinct physiological and behavioral responses. Furthermore, the ability of IL-13 to induce pain hypersensitivity raises the possibility that immunologically distinct conditions, including type 2 inflammatory responses, converge on shared central pain-modulatory mechanisms. Although direct activation of vBNST^LPS^ neurons by these inflammatory mediators and the requirement for these neurons in ligand-induced hypersensitivity remain to be established, these findings support a model of local immune-to-neuron communication similar to that previously identified for other sickness symptoms.

Interestingly, although activation of vBNST^LPS^ neurons induced both mechanical and thermal hypersensitivity, ablation selectively attenuated mechanical hypersensitivity during sickness. Similarly, attenuation of mechanical hypersensitivity and hunching following ablation was not accompanied by a reduction in facial grimace or stimulus-evoked freezing. These findings suggest that different components of sickness-associated pain are regulated by partially distinct or redundant mechanisms. The widespread projections of vBNST^LPS^ neurons provide several potential pathways through which these neurons may influence different dimensions of pain. In particular, their projections to the PAG and RVM could engage descending modulation of nociceptive transmission, while projections to regions such as the nucleus accumbens, lateral habenula, parabrachial nucleus and paraventricular thalamus could influence higher-order sensory and affective-motivational processing. Determining which of these pathways contribute to individual components of sickness-associated pain will be important for understanding the central organization of inflammatory pain.

An important finding of our study is that the broader sickness state may influence how pain is expressed behaviorally. Despite exhibiting robust mechanical and thermal hypersensitivity, sick mice did not exhibit a corresponding increase in several affective-motivational pain behaviors, including escape. In contrast, activation of vBNST^LPS^ neurons in the absence of sickness increased escape-related behaviors. Previous studies have demonstrated that competing physiological needs can alter behavioral responses to pain. For example, hunger suppresses behavioral responses to inflammatory pain through a projection from hypothalamic AgRP neurons to the parabrachial nucleus^29^. During sickness, the competing physiological demands associated with fighting infection may similarly constrain the expression of certain pain behaviors. However, unlike hunger-associated suppression of inflammatory pain, the potential suppression of escape behaviors during sickness occurs alongside pronounced increases in nociceptive sensitivity. Thus, while sickness may increase the salience of potentially harmful stimuli, the resulting behavioral responses may favor immobility or guarding over active escape. Consistent with this possibility, activation of vBNST^LPS^ neurons increased stimulus-evoked freezing without producing the generalized inactivity or defensive behaviors observed during sickness. Although the mechanisms through which sickness may suppress certain motivated pain behaviors remain unknown, these findings highlight the importance of considering the physiological and motivational state of an animal when interpreting behavioral measures of pain.

The functional dissociation between pain and other sickness symptoms also provides insight into the neural organization of sickness. Despite their proximity to fever-generating neurons in the preoptic area, neither activation nor ablation of vBNST^LPS^ neurons altered body temperature under the conditions examined. Furthermore, attenuation of mechanical hypersensitivity did not alleviate sickness-associated social withdrawal or suppression of voluntary activity. These findings suggest that neighboring neuronal populations exposed to an overlapping inflammatory environment can regulate distinct components of sickness and that the recruitment of these populations collectively generates a coordinated physiological and behavioral state.

Although our study focuses on acute systemic inflammation, the identification of immune-responsive neurons that regulate pain sensitivity has implications for understanding chronic inflammatory pain. Persistent or dysregulated immune activity is associated with numerous chronic pain conditions, including conditions characterized by widespread pain that cannot be readily attributed to localized tissue injury. It is possible that sustained inflammatory signaling within the brain maintains the recruitment of neuronal populations such as vBNST^LPS^ neurons, leading to persistent alterations in nociceptive processing. Alternatively, repeated recruitment of these neurons may induce long-lasting plasticity within downstream pain-processing circuits, allowing hypersensitivity to persist even after the initiating immune response has resolved. Examining the activity and functional contribution of vBNST^LPS^ neurons in models of persistent systemic inflammation, and determining whether inhibiting these neurons reverses established hypersensitivity, will distinguish these possibilities. Ultimately, our findings identify central neuroimmune signaling as a mechanism through which the inflammatory state of an animal can regulate pain sensitivity and suggest that dysregulation of this process may contribute to persistent inflammatory pain.

## Acknowledgements

This paper was typeset with the bioRxiv word template by @Chrelli: www.github.com/chrelli/bioRxiv-word-template

## Author contributions

J.N. and J.A.O. conceptualized the study and designed the experiments. J.N. and M.S. performed behavioral experiments. J.N., S.H., and C.M.P. analyzed behavioral data. J.N. performed stereotaxic surgeries. J.N. and S.H. performed histological experiments and imaging. M.S., R.E. and J.A.O. prepared samples for single-nucleus RNA sequencing. S.M. and C.M.C. performed computational analyses. C.M.P., S.H., J.A.S. and J.N. performed RNAscope experiments. J.N. performed inflammatory mediator infusion experiments. J.N and S.M. prepared figures. J.N. and J.A.O. wrote the manuscript. J.A.O and J.A.G. supervised the research and acquired funding.

## Materials and Methods

### Animals

Wild-type C57BL/6 mice, BALB/c mice, TRAP2 mice (Fos-2A-iCreER; stock no. 030323), Ai6 mice (Rosa26-LSL-ZsGreen1; stock no. 007906) and Ai9 mice (Rosa26-LSL-tdTomato; stock no. 007909) were obtained from The Jackson Laboratory, and breeding colonies were maintained at the University of Utah. TRAP2 × Ai9 mice were used for activity-dependent mapping experiments, TRAP2 × Ai6 mice were used for chemogenetic activation and neuronal ablation experiments, and TRAP2 mice without a germline fluorescent reporter were used for anterograde tracing experiments. Wild-type C57BL/6 mice were used for inflammatory mediator infusion experiments, and BALB/c mice were used as intruders in resident-intruder assays. Both male and female mice were used unless otherwise indicated. Mice were maintained on a 12-h light/12-h dark cycle at 22°C and 30–70% relative humidity with ad libitum access to food and water, except where otherwise indicated. Behavioral testing was performed during the light phase to minimize variability associated with the active state of the animal. All experimental procedures were performed in accordance with National Institutes of Health guidelines and approved by the University of Utah Institutional Animal Care and Use Committee (IACUC).

### Sickness induction and body temperature monitoring

Sickness was induced by intraperitoneal injection of lipopolysaccharide (LPS; 0.1 mg/kg, Sigma-Aldrich) or high-molecular-weight polyinosinic:polycytidylic acid (poly(I:C); 10 mg/kg, InvivoGen). Control mice received an equivalent volume of saline. Behavioral testing and body temperature measurements were performed 2 h after injection unless otherwise indicated.

To measure body temperature, temperature-sensitive transponders (UCT-2112-990, Unified Information Devices) were implanted subcutaneously in the dorsal interscapular region of mice anesthetized with isoflurane (2–4%). Mice recovered for one week prior to experiments. Mice were habituated to the testing room in their home cages for 1 h prior to injection. Body temperature was recorded at hourly intervals or immediately prior to behavioral testing using a handheld transponder reader (URH-300HP, Unified Information Devices).

### Activity-dependent genetic labeling and neuronal recruitment

To genetically target neurons activated during sickness, we used TRAP2 mice, which express an inducible Cre recombinase under the control of the Fos promoter^24,25^. Mice received an intraperitoneal injection of LPS, poly(I:C) or saline, followed 2 h later by an intraperitoneal injection of 4-hydroxytamoxifen (4-OHT; 50 mg/kg). Mice were maintained for at least two weeks following TRAP induction to allow for expression of Cre-dependent fluorescent reporters or virally delivered transgenes.

To identify neurons activated by both sickness and noxious stimulation, TRAP2 × Ai9 mice were TRAPed following administration of LPS, poly(I:C) or saline. Two weeks later, mice received a noxious pinprick to the hind paw (30-gauge needle, Henry Schein) every 30 s for 10 min, adapted from Corder et al.^19^. Mice were perfused 90 min after the final stimulus. To examine the reproducibility of neuronal recruitment during sickness and the overlap between neurons activated by distinct systemic immune challenges, LPS-TRAPed mice received a second injection of LPS or poly(I:C) two weeks after TRAP induction and were perfused 2 h later.

To examine whether sickness-responsive neurons were recruited during persistent localized inflammation, LPS-TRAPed mice received an intraplantar injection of 20 µL of complete Freund’s adjuvant (CFA; MilliporeSigma) or saline into the left hind paw two weeks following TRAP induction. CFA was diluted 1:1 in sterile saline, yielding a final mycobacterial component concentration of 0.5 mg/mL. Mice were perfused 72 h following injection. Brain tissue from all activity-dependent mapping experiments was processed for Fos immunohistochemistry as described below.

### Stereotaxic viral delivery

Stereotaxic surgeries were performed using an approach similar to that previously described^6^. Cre-dependent viral constructs were bilaterally injected into the vBNST (AP +0.25 mm, ML ±0.85 mm, DV −4.75 mm relative to bregma) using a Nanoject III (Drummond Scientific). Mice recovered for two weeks following surgery prior to TRAP induction. Viral targeting was verified histologically following completion of experiments. Mice were excluded from analysis if viral targeting extended beyond the anatomical boundaries of the vBNST or included neuronal populations in neighboring regions, such as the dorsal BNST or ventromedial preoptic area (VMPO).

### Chemogenetic activation and neuronal ablation

For chemogenetic activation of vBNST^LPS^ neurons, TRAP2 × Ai6 mice aged 8–16 weeks received bilateral injections of AAV8-hSyn-DIO-hM3D(Gq)-mCherry or AAV8-hSyn-DIO-mCherry (100 nL per hemisphere) into the vBNST. Mice were TRAPed following LPS administration two weeks after surgery, and behavioral testing commenced two weeks following TRAP induction. To activate vBNST^LPS^ neurons, mice received an intraperitoneal injection of clozapine-N-oxide (CNO; 3 mg/kg) dissolved in saline. Mice expressing hM3Dq were tested following administration of CNO or saline in separate sessions spaced at least three days apart. Control mice expressing mCherry received CNO. For mice undergoing multiple behavioral assays, successive CNO administrations were separated by 4-7 days6. Body temperature and behavioral responses were assessed 1 h after injection unless otherwise indicated.

For ablation of vBNST^LPS^ neurons, TRAP2 × Ai6 mice aged 8–16 weeks received bilateral injections of AAV8-EF1α-mCherry-FLEX-dtA or a Cre-dependent mCherry control virus (100 nL per hemisphere) into the vBNST. Mice were TRAPed following LPS administration two weeks after surgery. Four to five weeks following TRAP induction, mice received LPS, poly(I:C) or saline, and body temperature and behavioral responses were assessed 2 h later unless otherwise indicated. To minimize the effects of repeated LPS exposure, mice received a maximum of two LPS injections, one during TRAP induction and one during subsequent behavioral testing. Separate cohorts were used for behavioral assays as necessary.

### Mechanical and thermal sensitivity

Mice were individually placed in rectangular acrylic chambers (11 × 4.5 × 4.25 cm) positioned above an elevated stainless-steel mesh platform, allowing access to the plantar surface of the hind paw. Mice were habituated to the testing apparatus for at least three consecutive days prior to testing. Mechanical and thermal withdrawal thresholds were measured using electronic von Frey (MouseMet EvF) and thermal probe (MouseMet Hot) assays, respectively (Topcat Metrology Ltd., UK)^30^. Mechanical force or probe temperature was gradually increased until paw withdrawal occurred, and the corresponding force (g) or temperature (°C) was recorded. Three trials were performed per mouse for each assay, with a minimum interval of 5 min between trials. Measurements were averaged for each mouse.

### High-speed video analysis of pain-associated behaviors

To quantify paw withdrawal kinematics and stimulus-evoked pain-associated behaviors, mice were placed in acrylic chambers as described above and stimulated on the plantar surface of the hind paw with a 0.2-g von Frey filament, a 2.0-g von Frey filament (EB2-VFF, Bioseb) or a noxious pinprick (30-gauge needle, Henry Schein). Each mouse received one trial per stimulus in order of increasing stimulus intensity, with a minimum interval of 5 min between stimuli. Mouse testing order was randomized independently for each stimulus. Behavioral responses were recorded at 200 frames per second using Blackfly S monochrome cameras (BFS-U3-04S2M-C, Edmund Optics).

Paw withdrawal height and velocity were quantified manually using Photron FASTCAM Viewer 4 (PFV4), following an approach adapted from Burdge and colleagues^31^. Pixel distances were converted to millimeters using the known dimensions of the testing chamber. Paw withdrawal height was calculated as the vertical displacement of the hind paw from its position immediately prior to stimulation to the apex of the initial withdrawal movement. Withdrawal velocity was calculated by measuring the displacement of an identifiable point on the paw between two frames during the initial upward movement, after the paw had cleared the mesh platform and prior to reaching maximum height, and dividing by the elapsed time. Paw withdrawal height and velocity were expressed in millimeters and millimeters per second, respectively.

Stimulus contact lasted approximately 1 s, and behavioral responses were recorded for 30 s. Behaviors were manually scored by an observer blinded to treatment using The Observer XT (version 17, Noldus Information Technology), adapting the behavioral classification framework described by Corder et al.^19^. Attending behaviors included inspection, guarding, licking and sniffing directed toward the stimulated paw. Escape-related behaviors included locomotor escape, jumping, rearing and turning away from the stimulus. Rapid paw withdrawal was quantified separately and was not included in the escape category. Stimulus-evoked freezing was defined as continuous immobility lasting greater than 0.8 s, with breathing as the only visible movement. Behavioral durations were quantified using mutually exclusive behavioral codes from 1 to 30 s of each recording. Total behavioral durations were calculated by summing the duration of individual behaviors across the three stimulus conditions for each mouse.

### Mouse Grimace Scale

To assess spontaneous pain-associated facial expressions, mice were recorded for 10 s at 200 frames per second in chambers to which they had previously been habituated. No external noxious stimuli were applied during recording. Videos were collected 2 h after LPS or saline administration in systemic immune challenge and neuronal ablation experiments, 1 h after CNO or saline administration in chemogenetic activation experiments, and 30 min after local inflammatory mediator or vehicle administration.

Facial expressions were scored using a modified Mouse Grimace Scale (MGS)^22^. A custom script randomly selected 10 frames from each second of video, yielding 100 candidate frames per mouse. Frames in which one or more facial action units were obscured were excluded, and five eligible frames were randomly selected for each mouse. The presentation order of frames was randomized using Research Randomizer. Two observers blinded to treatment independently scored five facial action units (orbital tightening, nose bulge, cheek bulge, ear position and whisker change) on a scale of 0 (absent), 1 (moderate) or 2 (clearly present). Scores for each action unit were averaged across the five frames and two observers. A composite MGS score was obtained for each mouse by averaging the five action unit scores.

### Resident-intruder assay

Social behaviors were assessed using a resident-intruder assay adapted from Sattler et al.^23^. An unfamiliar BALB/c intruder matched to the resident for sex, age and body weight was introduced into the resident’s home cage, and interactions were recorded from above for 10 min. Intruder assignments were randomized such that residents encountered a different intruder during each testing session. Behavioral durations were manually scored by an observer blinded to treatment using The Observer XT (version 17, Noldus Information Technology).

Social investigation behaviors included investigation of the face and anogenital region of the intruder. Aggression-associated behaviors included chasing, mounting, allogrooming, tussling and biting. Defensive behaviors included freezing and cornering. Time spent hunching, burrowing and self-grooming was also quantified during the 10-min encounter. Total social investigation was calculated as the sum of facial and anogenital investigation durations for each mouse. To visualize the relative distribution of investigation behaviors, durations for each investigation category were summed across mice within each treatment group and expressed as a percentage of the total investigation duration of that group.

### Voluntary wheel running

Mice had access to home-cage running wheels (Columbus Instruments, part no. 0294-4020) for one week in the housing room, followed by one week of habituation to the testing room with continued wheel access. Wheel running activity was recorded for 48 h prior to and 48 h following administration of LPS, saline or CNO, as indicated. All injections were performed 8 h prior to the onset of the dark phase. Wheel revolutions were recorded using CI-Link software (Columbus Instruments) and exported in 1-h time bins. Running distance was calculated by multiplying the number of wheel revolutions by the circumference of the wheel (0.289 m). Total running distance was calculated separately for each of the two dark phases following injection.

### Food intake and open-field exploration

For food intake measurements, mice were food-deprived overnight for 18 h with ad libitum access to water and habituated to the testing room for 1 h prior to administration of CNO or saline. One hour following injection, body temperature was measured and a pre-weighed chow pellet was placed in the home cage of each mouse. Food consumption was measured over the subsequent 1 h and calculated as the difference between the initial and remaining food weight.

For open-field testing, hM3Dq-expressing mice received saline or CNO in separate testing sessions. One hour following injection, mice were placed in the center of a 43 × 43 cm arena with 30-cm-high walls and allowed to freely explore for 10 min under standard overhead room lighting. The arena was divided into a 6 × 6 grid, with the central 4 × 4 cells defining the center zone and the outermost cells defining the peripheral zone. Total distance traveled and time spent in the center and peripheral zones were quantified using EthoVision XT (version 17, Noldus Information Technology). The arena was cleaned with 70% ethanol between testing sessions.

### Immunohistochemistry and quantification of neuronal recruitment

Mice were transcardially perfused with 4% paraformaldehyde (PFA). Brains were dissected, post-fixed overnight in 4% PFA, washed three times in phosphate-buffered saline (PBS) and cryoprotected in 30% sucrose. Coronal sections (50 µm) were collected using a freezing microtome (Leica). Free-floating sections were blocked for 1 h at room temperature in PBS containing 5% goat serum, 3% fetal bovine serum and 0.3% Triton X-100. Sections were incubated overnight at 4°C with rabbit anti-Fos primary antibody (1:1,000; clone 9F6, Cell Signaling Technology) diluted in blocking solution. Following washes in PBS, sections were incubated for 2 h at room temperature with Alexa Fluor 488-conjugated goat anti-rabbit secondary antibody (1:1,000; A11008, Invitrogen). Sections were washed in PBS, mounted onto Superfrost Plus slides and coverslipped with Vectashield Vibrance mounting medium containing DAPI. Sections were imaged using a Zeiss Axio Scan slide scanner with a 10× objective at a resolution of 0.65 µm per pixel.

Brain regions were delineated using anatomical landmarks and the Mouse Brain in Stereotaxic Coordinates atlas (Paxinos and Franklin, 2001). Fos-positive, tdTomato-positive and double-labeled cells were quantified using QuPath^32^. For each brain region, cell counts were summed across sections for each mouse. Overlap between TRAPed neurons and neurons expressing Fos following noxious stimulation was calculated as the percentage of Fos-positive cells that also expressed tdTomato. Percentages were calculated for individual mice and averaged within each treatment group. For quantification of total TRAPed and Fos-positive cells in the vBNST, cells were counted across seven consecutive sections spanning approximately +0.30 to 0.00 mm relative to bregma.

### Single-nucleus RNA sequencing and analysis

Male and female mice received an intraperitoneal injection of LPS (0.1 mg/kg) or saline, and tissue containing the vBNST and surrounding preoptic region was dissected 2 h later. Tissue from five mice of the same sex and treatment condition was pooled to generate each biological replicate. Six biological replicates were collected per treatment condition, consisting of three male and three female replicates. Nuclei were isolated using the Chromium Nuclei Isolation Kit with RNase Inhibitor (10x Genomics, PN-1000494), and sequencing libraries were prepared using the Chromium Next GEM Single Cell 3′ Gene Expression workflow. Libraries were sequenced on an Illumina NovaSeq X using 150-bp paired-end reads, targeting approximately 300 million read pairs per sample. Sequencing reads were aligned to the mouse reference genome using Cell Ranger (10x Genomics).

Single-nucleus RNA sequencing data were analyzed using Seurat in R, following an approach similar to that previously described6. Following quality control, gene expression data were normalized using SCTransform, and datasets were integrated using canonical correlation analysis (CCA). 110,610 nuclei were clustered using unsupervised graph-based clustering and annotated based on the expression of established molecular markers. Neuronal populations were subsequently subsetted and reclustered. Clusters enriched for striatal marker genes (Pde10a, Rgs9, Adora2a, Gpr6 and Gpr88) were excluded from subsequent analyses. Following refinement of neuronal cluster identities and exclusion of non-neuronal and paraventricular hypothalamic populations, 38,743 nuclei falling into 42 neuronal clusters were retained for analysis.

To identify neuronal populations recruited during systemic inflammation, we examined mean Fos expression and the percentage of Fos-expressing nuclei within each neuronal cluster. Nuclei with detectable Fos transcripts were classified as Fos-positive. The percentage of Fos-positive nuclei was calculated for each sample and cluster containing at least 10 nuclei, and percentages were averaged within each treatment condition. A pseudocount of 0.1 percentage points was added to each treatment mean prior to calculating the log_2_ ratio of LPS to saline. LPS-responsive neuronal clusters were selected based on three criteria: greater than 10 Fos-expressing nuclei across the pooled LPS and saline samples, a log_2_ fold change of at least 1.5 in the percentage of Fos-expressing nuclei following LPS administration, and detectable Fos expression in at least 1.5% of all nuclei within the cluster across pooled LPS and saline samples. Four neuronal clusters (5, 21, 28 and 32) met these criteria and were selected for further molecular characterization.

Molecular marker expression was summarized based on mean gene expression and the fraction of nuclei with detectable transcripts. Expression of inflammatory receptors was compared across the four LPS-responsive neuronal populations using gene-wise z-scores of mean expression across all nuclei within each cluster. Expression of inflammatory ligands was examined in barrier- and vascular-associated non-neuronal cell populations (1,866 nuclei) following LPS or saline administration. Male and female samples were combined for the analyses presented here.

### Fluorescent in situ hybridization

Double- and triple-label fluorescent in situ hybridization was performed using the RNAscope Multiplex Fluorescent Reagent Kit v2 (Advanced Cell Diagnostics, ACD) according to the manufacturer’s instructions with minor modifications. Fresh-frozen brains were sectioned at 16 µm using a cryostat (Leica CM3050S), and sections were stored at −80°C until processing. Slides were thawed and fixed in 4% PFA for 15 min, followed by sequential dehydration in 50%, 75% and 100% ethanol. Sections were permeabilized using Protease III (ACD) for 27 min at room temperature and subsequently processed according to the manufacturer’s instructions. Probes targeting Pnoc, Penk and Crh were obtained from ACD. Fos immunohistochemistry and RNAscope were performed in separate staining procedures. Sections were imaged at 20× magnification using a Zeiss Axioscope 7 microscope and ZEN imaging software.

### Local administration of inflammatory mediators

Male and female wild-type mice were stereotaxically implanted with a single midline guide cannula (Doric Lenses) targeting the vBNST region and recovered for two weeks prior to experiments. An injector extending 0.5 mm beyond the guide cannula was used to deliver inflammatory mediators. Recombinant carrier-free IL-1β (401-ML-005/CF), CX3CL1 (458-MF-025/CF), TNF-α (410-MT-010/CF), IL-13 (413-ML-005/CF), IL-10 (417-ML-005/CF) and IL-17A (7956-ML-010/CF) were obtained from Bio-Techne and prepared at a concentration of 20 ng/µL in artificial cerebrospinal fluid (aCSF; 3525/25ML, Bio-Techne). A volume of 200 nL (4 ng of inflammatory mediator) was infused at a rate of 0.1 µL/min. The injector remained in place for an additional 2 min prior to slow withdrawal. Control infusions consisted of 200 nL of aCSF. Infusions were performed in the absence of a systemic immune challenge. Treatment order was randomized, and infusion sessions were separated by at least one week.

Mice were habituated to the behavioral testing apparatus for three consecutive days prior to testing and for 15 min beginning 15 min following infusion. Facial expressions were recorded 30 min after infusion for Mouse Grimace Scale analysis, immediately followed by assessment of mechanical withdrawal thresholds.

To visualize the spatial distribution of locally administered inflammatory mediators, Alexa Fluor 594-conjugated dextran (10 kDa; 5 mg/mL in aCSF; D22913, Invitrogen) was infused at a rate of 0.1 µL/min. Brain tissue was collected 30 min following infusion for histological examination.

### Anterograde tracing

To examine the projections of vBNST^LPS^ neurons, adult male TRAP2 mice received bilateral injections of AAV1-hSyn-FLEX-mGFP-2A-Synaptophysin-mRuby (Addgene; 50 nL per hemisphere) into the vBNST. Mice were TRAPed following LPS administration two weeks after surgery. Two weeks following TRAP induction, mice were transcardially perfused with 4% PFA, and brains were cryoprotected in 30% sucrose. Serial coronal sections (50 µm) were collected using a freezing microtome, mounted onto Superfrost Plus slides and coverslipped with Vectashield Vibrance mounting medium containing DAPI. Sections were imaged using a Zeiss Axio Scan slide scanner with a 10× objective. The distribution of membrane-targeted GFP-labeled axons was examined throughout the brain using ZEN imaging software and anatomical landmarks. Representative images of projection fields with consistent labeling across six mice are presented.

### Statistical analysis

Statistical analyses of behavioral and histological data were performed using GraphPad Prism. Two-group comparisons were performed using unpaired t-tests or Mann-Whitney tests, as indicated. Comparisons involving three or more groups were performed using Kruskal-Wallis tests followed by Dunn’s multiple-comparison tests or two-way analysis of variance (ANOVA) followed by Šídák’s multiple-comparison tests, as indicated. Facial and anogenital investigation durations were analyzed using two-way ANOVA followed by Fisher’s uncorrected least significant difference tests. Comparisons of mechanical withdrawal thresholds and facial grimace scores following local administration of inflammatory mediators were performed using Kruskal-Wallis tests followed by Dunn’s multiple-comparison tests, with aCSF as the reference condition.

For chemogenetic activation and inflammatory mediator infusion experiments, not all mice were tested under every treatment condition. Observations were analyzed as unpaired, including those from mice that contributed measurements under multiple treatment conditions. Individual mice constituted the experimental units for behavioral and quantitative histological analyses, and multiple measurements within each mouse and condition were averaged or summed as described above. For single-nucleus RNA sequencing experiments, each independently prepared tissue pool constituted a biological replicate.

Data from male and female mice were combined unless statistically significant differences between sexes were detected. In behavioral graphs, open and filled circles represent individual female and male mice, respectively. Sample sizes, statistical tests and multiple-comparison procedures are indicated in the corresponding figure legends. Statistical significance was defined as p < 0.05.

**Supplementary Figure 1.**
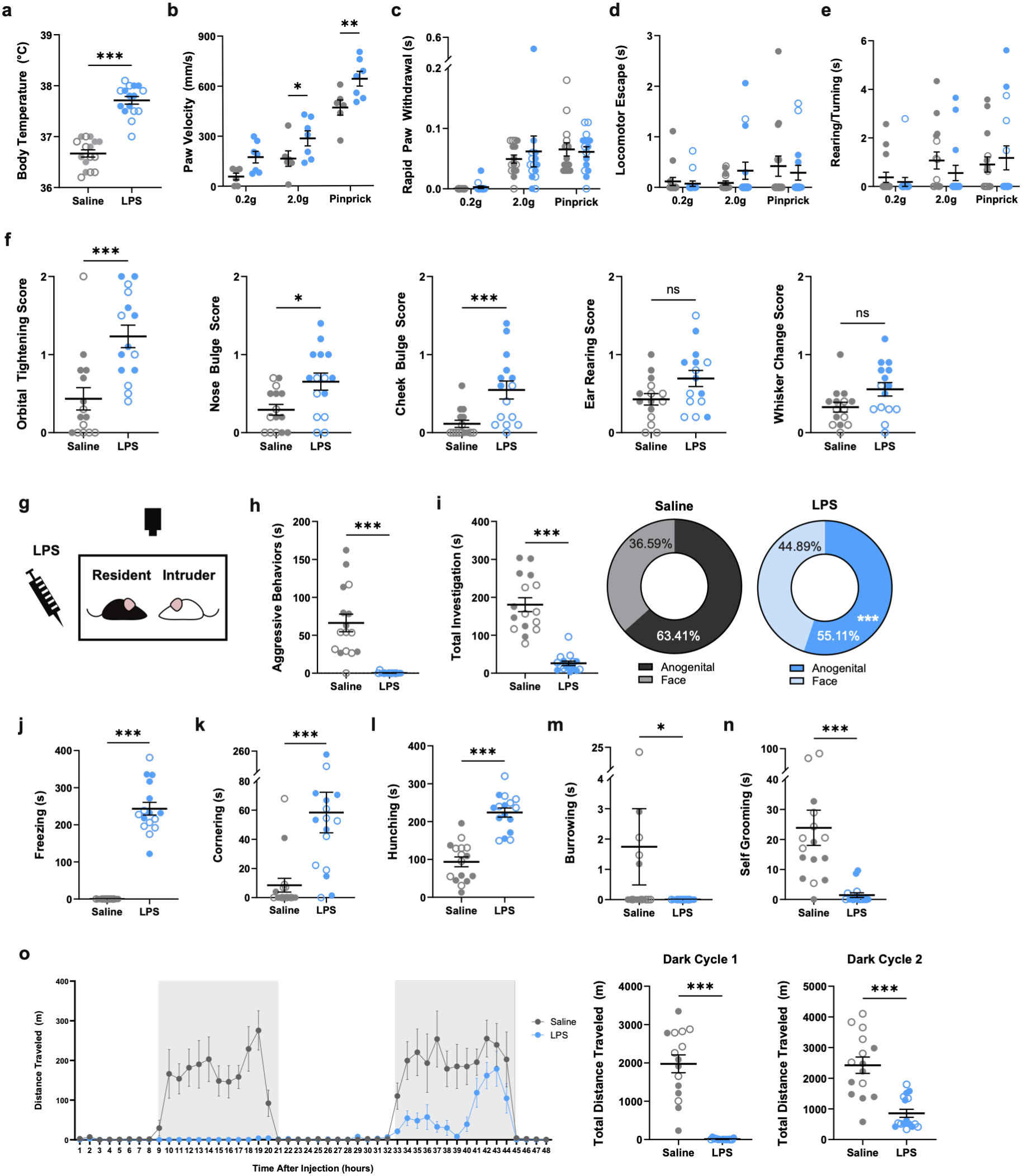
Additional characterization of pain-associated and sickness behaviors following systemic inflammation. **(a)** Body temperature 2 h following administration of saline or LPS (n = 16 mice/group). **(b)** Paw withdrawal velocity following stimulation with a 0.2-g von Frey filament, a 2.0-g von Frey filament or a noxious pinprick (n = 6-7 mice/group). **(c-e)** Duration of rapid paw withdrawal **(c)**, locomotor escape **(d)** and rearing or turning **(e)** following mechanical stimulation (n = 14-15 mice/group). **(f)** Individual facial action unit scores for orbital tightening, nose bulge, cheek bulge, ear position and whisker change (n = 15 mice/group). **(g)** Schematic of the resident-intruder assay used to assess social and sickness-associated behaviors. **(h**,**i)** Duration of aggressive behaviors **(h)** and social investigation **(i)**. Donut charts indicate the relative proportions of social investigation directed toward the anogenital region and face of the intruder. **(j-n)** Duration of freezing **(j)**, cornering **(k)**, hunching **(l)**, burrowing **(m)** and self-grooming **(n)** during the 10-min resident-intruder encounter (n = 16 mice/group). **(o)** Voluntary wheel running distance in 1-h intervals over 48 h following saline or LPS administration and total distance traveled during the first and second dark phases (n = 15-16 mice/group). Shaded regions indicate the dark phases. Gray and blue indicate saline- and LPS-treated mice, respectively. Filled and open circles represent individual male and female mice, respectively. Data are presented as mean ± SEM. *p < 0.05, **p < 0.01, ***p < 0.001; ns, not significant.

**Supplementary Figure 2.**
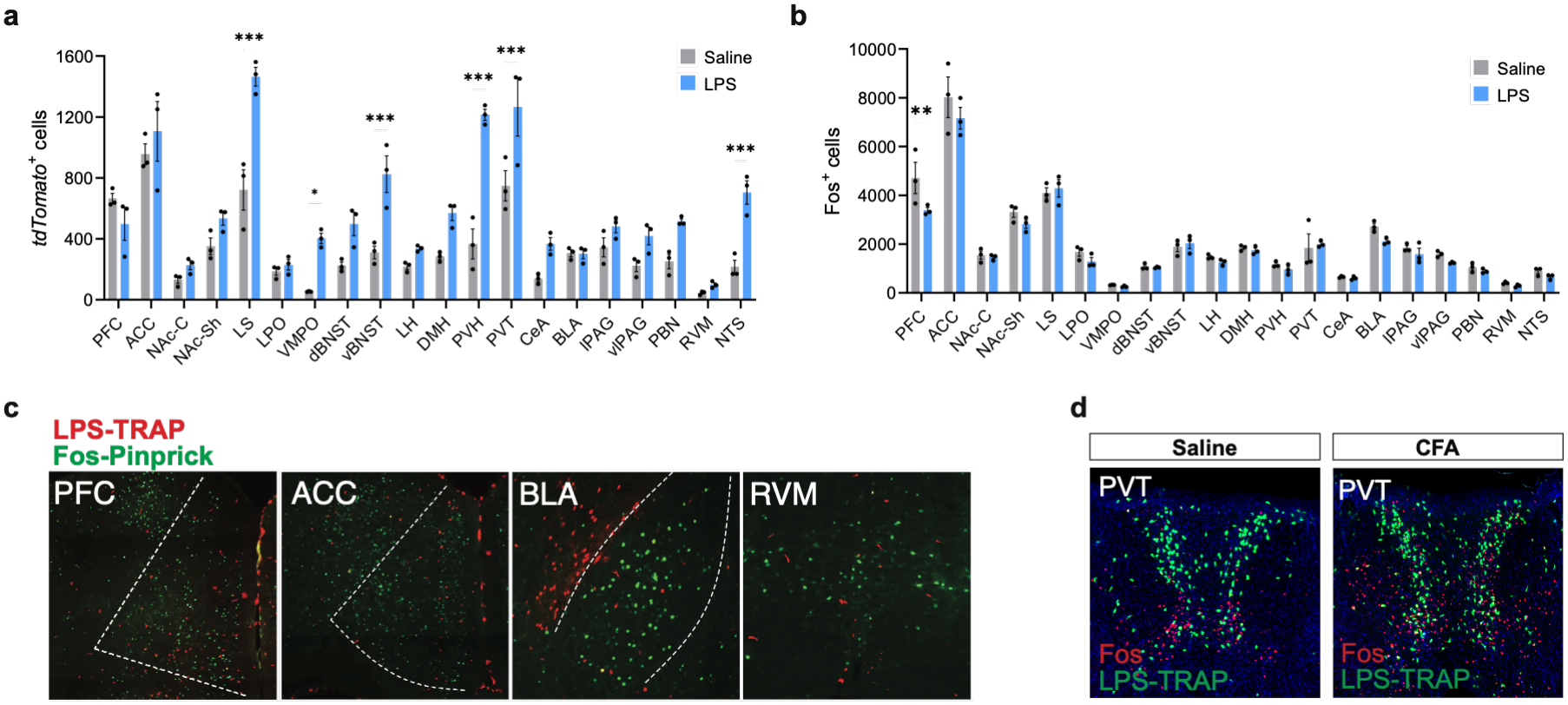
Additional characterization of sickness-responsive neurons. **(a, b)** Number of TRAPed (tdTomato-positive) neurons (**a)** and pinprick-responsive (Fos-positive) neurons **(b)** across 20 brain regions following saline- or LPS-TRAP (n = 3 mice/group). **(c)** Representative images of canonical pain processing brain regions showing LPS-TRAPed neurons and Fos+ neurons following noxious stimulation. **(d)** Representative fluorescence images of LPS-TRAPed and Fos-positive neurons in the paraventricular thalamus (PVT) 72 h following intraplantar administration of saline or CFA.

**Supplementary Figure 3.**
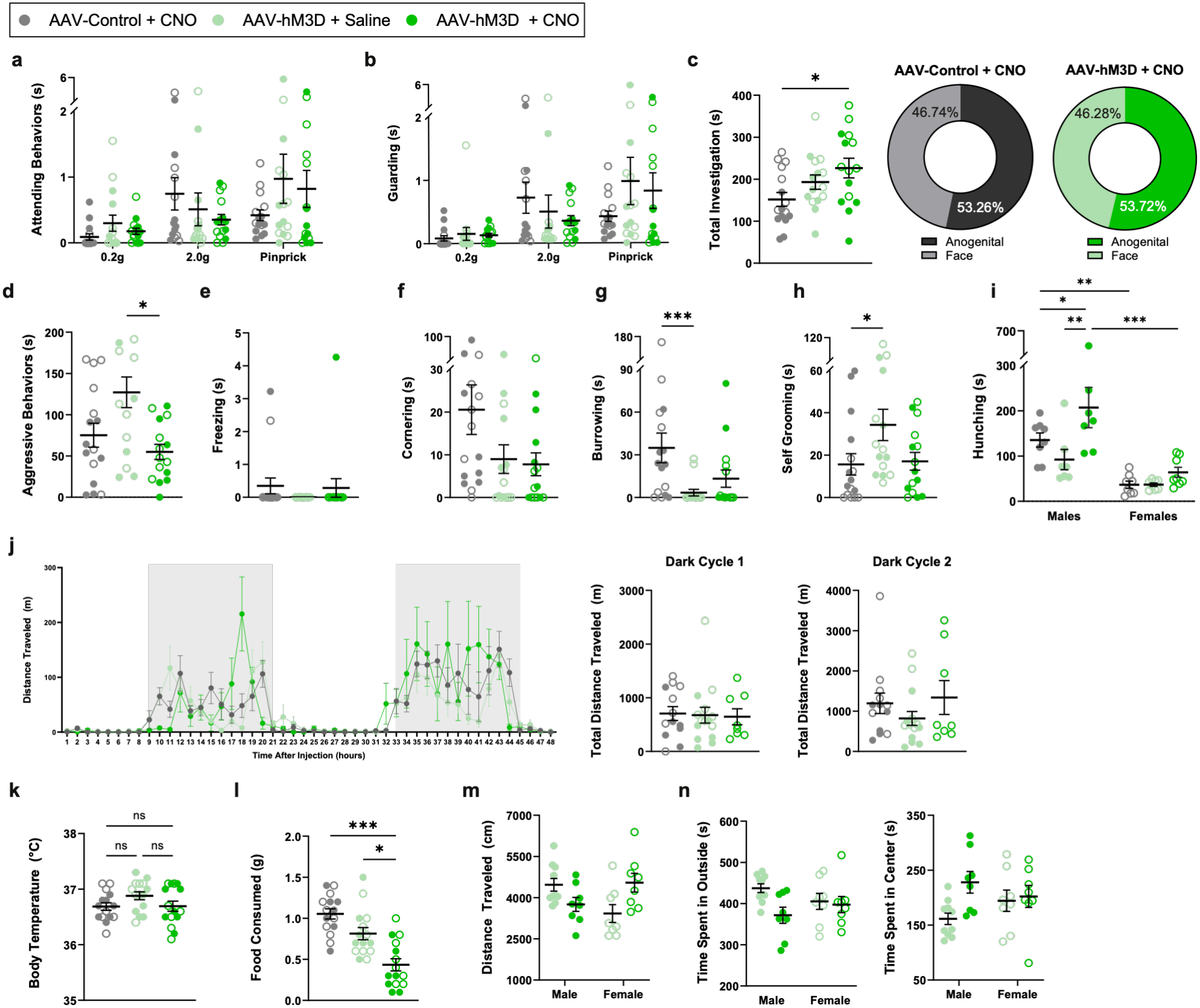
Additional behavioral characterization following activation of sickness-responsive vBNST neurons. **(a, b)** Duration of paw-directed attending behaviors **(a)** and guarding **(b)** following stimulation with a 0.2-g von Frey filament, a 2.0-g von Frey filament or a noxious pinprick (n = 14-15 mice/group). **(c)** Total duration of social investigation and proportion of investigation directed toward the anogenital region or face during the resident-intruder assay (n = 15-16 mice/group). **(d-h)** Duration of aggressive behaviors **(d)**, social freezing **(e)**, cornering **(f)**, burrowing **(g)** and self-grooming **(h)** during the 10-min resident-intruder encounter (n = 12-16 mice/group in d; n = 15-16 mice/group in e-h). **(i)** Duration of hunching during the resident-intruder assay in male and female mice (n = 7-8 mice/group/sex). **(j)** Voluntary wheel running distance in 1-h intervals over 48 h and total distance traveled during the first and second dark phases following saline or CNO administration (n = 8-15 mice/group). Shaded regions indicate the dark phases. **(k, l)** Body temperature **(k)** and food consumption over a 1-h period **(l)** following chemogenetic activation of vBNST^LPS^ neurons (n = 15 mice/group). **(m, n)** Total distance traveled **(m)** and time spent in the peripheral and center zones **(n)** of an open-field arena following saline or CNO administration in hM3Dq-expressing male and female mice (n = 8-10 mice/group/sex). Gray indicates control virus-expressing mice administered CNO. Light green and dark green indicate hM3Dq-expressing mice administered saline or CNO, respectively. Filled and open circles represent individual male and female mice, respectively. Data are presented as mean ± SEM. *p < 0.05, **p < 0.01, ***p < 0.001; ns, not significant.

**Supplementary Figure 4.**
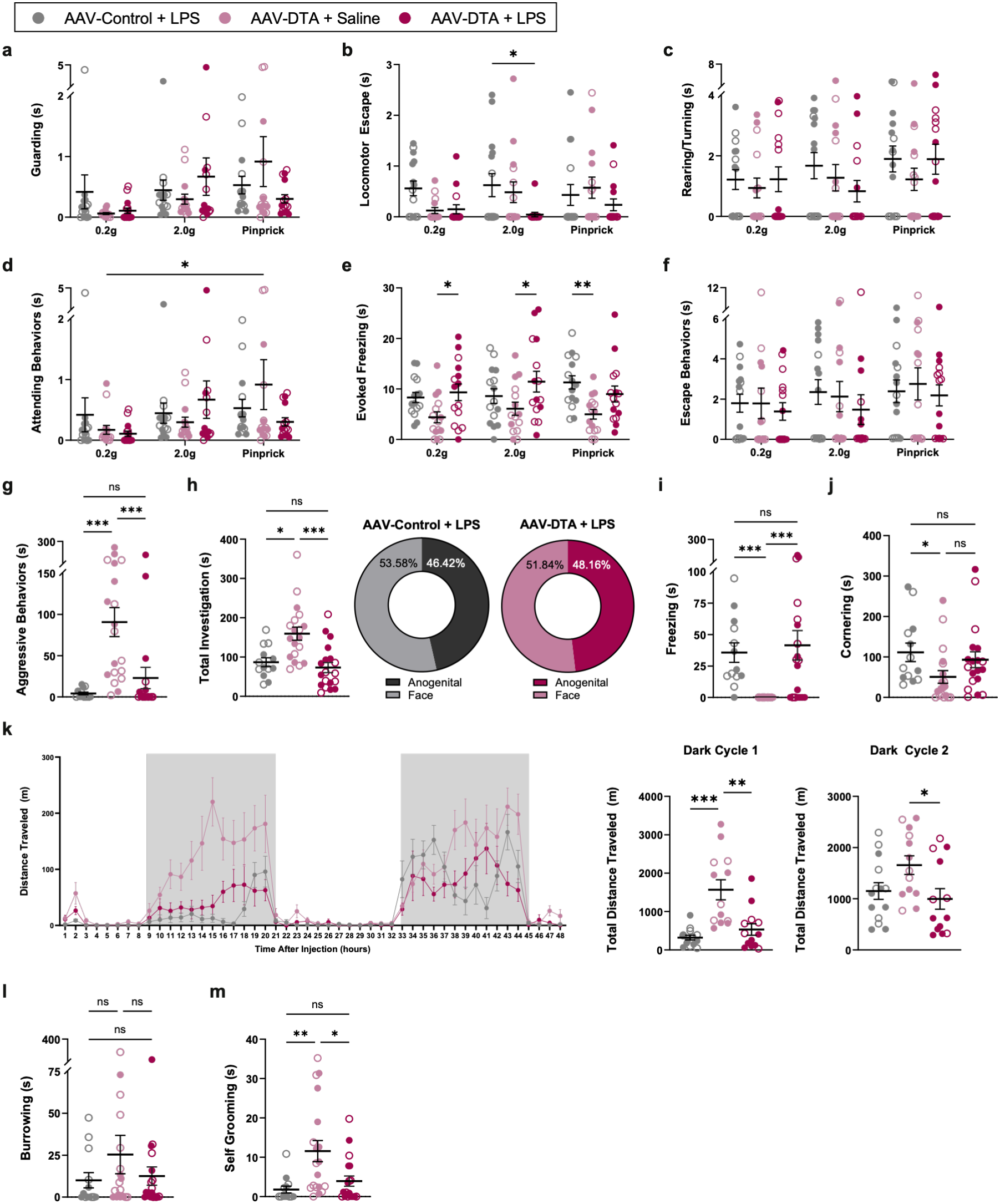
Additional behavioral characterization following ablation of sickness-responsive vBNST neurons. **(a-f)** Duration of paw guarding **(a)**, locomotor escape **(b)**, rearing or turning **(c)**, paw-directed attending behaviors **(d)**, stimulus-evoked freezing **(e)** and escape behaviors **(f)** following stimulation with a 0.2-g von Frey filament, a 2.0-g von Frey filament or a noxious pinprick (n = 15 mice/group). (**g, h)** Duration of aggressive behaviors **(g)** and total social investigation **(h)** during the 10-min resident-intruder encounter. Donut charts indicate the relative proportions of social investigation directed toward the anogenital region and face of the intruder in LPS-treated mice. **(i, j, l, m)** Duration of social freezing **(i)**, cornering **(j)**, burrowing **(l)** and self-grooming **(m)** during the resident-intruder encounter (n = 13-19 mice/group in g-j, l, m). **(k)** Voluntary wheel running distance in 1-h intervals over 48 h and total distance traveled during the first and second dark phases following saline or LPS administration (n = 13-14 mice/group). Shaded regions indicate the dark phases. Gray indicates control virus-expressing mice administered LPS. Light pink and dark pink indicate DTA-expressing mice administered saline or LPS, respectively. Filled and open circles represent individual male and female mice, respectively. Data are presented as mean ± SEM. *p < 0.05, **p < 0.01, ***p < 0.001; ns, not significant.

**Supplementary Figure 5.**
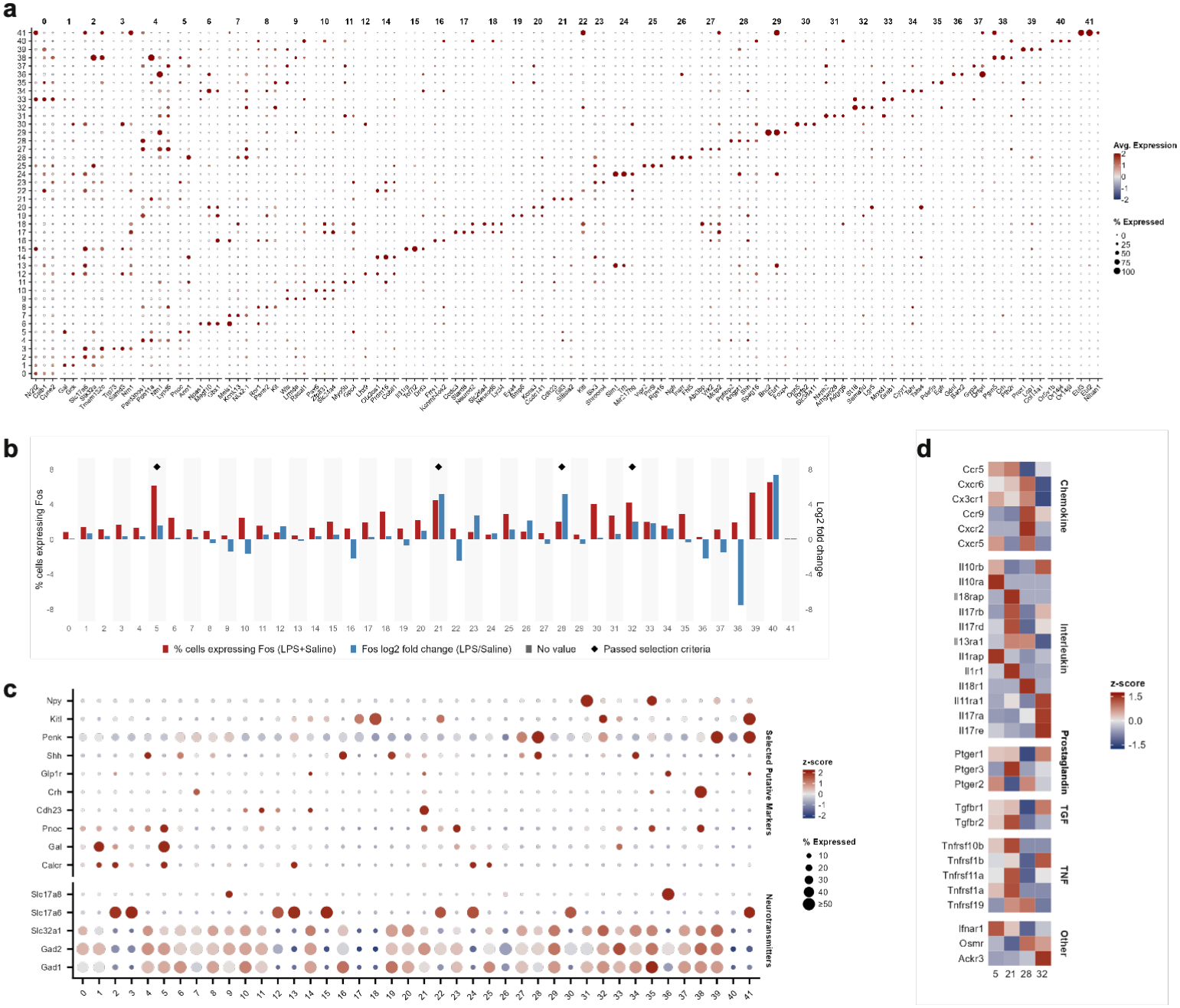
Molecular characterization of sickness-responsive neurons. **(a)** Expression of top molecular markers across 42 clusters following exclusion of striatum-enriched neuronal populations and reclustering. **(b)** Percentage of Fos-expressing nuclei across pooled saline and LPS samples (red) and log_2_ fold change in the percentage of Fos-expressing nuclei following LPS administration relative to saline controls (blue). Diamonds indicate neuronal clusters that met the selection criteria. **(c)** Dot plot showing the expression of selected molecular markers and neurotransmitter-associated genes across neuronal clusters. Dot size represents the percentage of nuclei expressing each gene, and color represents relative expression (z-score). **(d)** Expanded panel of inflammatory receptor expression across the four LPS-responsive neuronal clusters, expressed as gene-wise z-scores.

